# Dystroglycan-1 (DAG-1) restoration suppresses pancreatic cancer and remodels the tumor microenvironment

**DOI:** 10.64898/2026.12.12.773569

**Authors:** Olamide T. Olaoba, Rajkishor Pandey, Shuaiqi Li, Shivesh Mishra, Cara Ann Bartlett, Bravada M. Hill, Ryan Englander, Hannumappa Ananda, Andrew Liss, Kun Cheng, Eric T. Kimchi, Kevin F. Staveley-O’Carroll, Guangfu Li

## Abstract

The association between dystroglycan-1 (DAG1) expression and pancreatic ductal adenocarcinoma (PDAC) development is emerging; however, the exact role of DAG1 in PDAC progression is poorly explored. To define its role *in vitro* and *in vivo*, we employed functional genomics to induce DAG1 overexpression and knockdown in mouse PDAC cells. DAG1 overexpression caused significant suppression of colony formation in PDAC cells and delayed tumor formation markedly in orthotopic mouse models. To explore the therapeutic value of DAG1, we developed DAG1-encoding AAV8 virus under the control of tumor-specific COX2 minimal promoter. Administration of AAV8-DAG1 therapy caused significant tumor suppression and demonstrated potential synergy with chemotherapy in mouse cell- and human cell-induced xenografts. IHC analysis revealed increased apoptosis, reduced proliferation, and diminished vascularization following AAV8-DAG1 therapy treatment. Bulk RNA sequencing analysis identified GREM1 and CXCL5 genes as DEGs in DAG1-modulated cells. Validation experiments and single nucleus RNA sequencing analysis showed that DAG1 is negatively correlated to GREM1 and CXCL5 suggesting the role of DAG1 in stroma remodeling and immune modulation. Together, our comprehensive studies provide robust preclinical evidence that designates DAG1 as a promising target for PDAC treatment.

## Introduction

Pancreatic ductal adenocarcinoma (PDAC), most common type of pancreatic cancer (PC), is a highly lethal malignancy ^1^ often diagnosed at advanced stage. Patients diagnosed at early stages have a higher survival chance than late stage. The 5-year relative survival rate for PC patients with localized and regional stage tumors is 44% and 17% respectively, whereas patients diagnosed with distant SEER stage tumors have 5-year relative survival rate of 3%. While the combined 5-year OS for PC patients is 13% ^2^, this generally represents an improved outcome credited to the evolving treatment strategies since the last 2 decades.

Surgery represents the most effective modality for PC treatment. However, patients with resectable tumors, constitute no more than 20% of the PC population and are often presented with early-stage tumors. These patients benefit from surgery with relatively higher survival rates compared to patients with borderline resectable tumors. Despite its effectiveness, postoperative recurrence has been one of the most challenging outcome of surgery ^3^. The use of chemo-radiation protocols as neoadjuvant has been helpful to estimate tumor aggressiveness while making surgical decisions. Further, chemotherapy and radiation therapies are the major standard-of-care combinations for unresectable tumors. With the recent advances in multidisciplinary treatment approach and the inclusion of heavy-ion therapy, unresectable pancreatic cancer patients are now being treated with ‘conversion surgery’, a term that is recently added to the 8^th^ edition of the General Rules for Study of Pancreatic Cancer ^4^.

The use of immunotherapy is challenging in the treatment of pancreatic cancer ^5^. To date, only pembrolizumab, a PC-specific immunotherapy, has been approved by FDA for PC patients with advanced, unresectable cancer, having high MSI. Breakthroughs in molecular profiling have revealed actionable targets for the development of targeted therapies. This new generation therapy is evolving and through these strategies, many preclinical studies have demonstrated the therapeutic value of many target molecules, few of which are now in clinical trial ^6, 7^.

Recently, we identified ankyrin repeats and BTB/POZ domain containing protein-2 (ABTB2) as an unrecognized factor causing PC suppression through ubiquitin-mediated degradation of TRAP1 and attenuation of its oncogenic signaling ^1^. RNA-Seq analysis revealed dystroglycan-1 (DAG1) as one of the differentially expressed genes in ABTB2 overexpression cell (Fig S1). Our data consistently showed a positive correlation between ABTB2 and DAG1 expressions. DAG1 is an heterodimeric transmembrane protein that consist of alpha extracellular and beta integral subunits that forms part of the large dystrophin-associated protein complex ^8^. The role of DAG1 in many solid malignancies has been reported. Identified as one of the 13 differentially downregulated ECM-receptor pathway proteins, DAG1’s low expression in grade 3 cervical intraepithelial neoplasia suggests a negative correlation with cervical cancer progression ^9^. The reduced expression of DAG1 has also been reported in esophageal squamous cell carcinoma ^10^, leukemia ^11^, colorectal ^12^, tongue ^13^, breast ^14^, prostate ^15^, and vulvar cancers ^16^. However, only a few studies have highlighted DAG1 in pancreatic cancer. Jiang and colleagues reported a correlation between reduced α-DAG1 expression and shortened patient survival in pancreatic cancer ^17^. A recent finding also showed that the reduction in DAG1 expression is associated with pancreatic acinar-to-ductal metaplasia ^18^. This data suggests a correlation between DAG1 and PC initiation. However, to date, no study has explored the mechanistic role and therapeutic value of DAG1 in pancreatic cancer. This critical knowledge gap gave us the rationale to comprehensively explore DAG1 in PC context.

In this study, we induced loss and gain of DAG1 function in PDAC cell lines using shRNA and overexpression lentiviruses. We showed that PC progression is significantly correlated with loss of DAG1 expression. DAG1 overexpression consistently suppressed PC growth in our *in vitro* and *in vivo* studies. Further, we harnessed the therapeutic value of DAG1 by developing recombinant AAV serotype 8, which expresses DAG1 under a tumor-specific COX2 promoter. Intratumor administration of this therapy significantly suppressed tumor growth and angiogenesis in subcutaneous models of mouse and human PDAC. It also showed potential therapeutic synergy when combined with 5-florouracil. Mechanistically, we identified GREM1 protein, a tumor microenvironment factor that plays vital role in epithelial to mesenchymal plasticity ^19^, and C-X-C motif chemokine ligand 5 (CXCL5). Our validation study and single-nucleus RNA sequencing analysis showed that DAG1 is negatively correlated to both GREM1 secretion and CXCL5 expression. Overall, our data signifies DAG1-based therapeutic approach as a promising treatment strategy in future clinical trials.

## Materials and Methods

### Cell culture

Mouse PDAC cell line Panc02 (RRID: CVCL_D627) was obtained from the National Institute of Health (NIH, Maryland, USA). Mouse Kras^G12D^ cell line, also called UN-KC-6141 (RRID: CVCL_1U11) is derived from pancreatic tumor of a Kras^G12D^; Pdx1-Cre (KC) mouse at 50 weeks of age and was a gift from Dr. Surinder K. Batra at the University of Nebraska Medical Center ^20^. Human PDAC cell line ASPC1 (RRID: CVCL_0152 was obtained from the American Type Culture Collection (ATCC, Manassas, VA, USA). Cells were selected for this study because they were derived from PDAC tumor-bearing mouse or human PDAC patients. Thus, these cells harbor mutations that exactly mimic the clinical scenarios and therefore represent a valuable cell model for our current study. All cells are contamination-free and cultured at 37^°^C and 5% CO_2_ in Dulbecco’s Modified Eagle’s Medium (DMEM) (Gibco, NY, USA) supplemented with 10% fetal bovine serum (Gibco), 2 mmol/L L-glutamine, 10 mmol/L HEPES, 100 U/mL penicillin, and 100 µg/mL streptomycin.

### Generation of DAG1 overexpression or knockdown and the establishment of stable cell lines

Recombinant lentivirus expressing DAG1 or shRNA were designed and produced as previously described^1^. To generate stable cells with DAG1 overexpression, pancreatic cancer cell lines were transduced with DAG1 overexpression lentivirus, and medium was changed after to prevent polybrene (5 µg/mL)-induced toxicity. 2 µg/mL puromycin was added to the culture medium 16 hours later. Two days post-transduction, cells were passaged at a low frequency with a limited dilution method to generate single cell clones. Clones were expanded and DAG1 expression was validated by qPCR and western blotting. Similar approach was employed to induce stable cells with shRNA-mediated DAG1 knockdown.

### Immunohistochemistry staining (IHC)

Pancreas or tumor tissues were fixed with 10% neutral buffered formalin and embedded in paraffin. Tissue sections were processed at the UConn Health IHC Core. To perform IHC, tissue sections were de-paraffinized with xylene, rehydrated with different grades of ethanol (100%, 95%, 80%, and 70%), steamed in citrate for antigen retrieval (Vector Laboratories Inc., Burlingame, CA), permeabilized with 0.2% Triton X-100, blocked with serum, and incubated with BLOXALL reagent (Vector Laboratories Inc., Burlingame, CA) to quench endogenous peroxidase. Next, the sections were incubated in succession with corresponding primary antibodies, secondary antibodies, and DAB substrate at the optimized concentration to develop color. Finally, slides were briefly incubated with hematoxylin, air dried, and mounted. Microscopic images were subsequently acquired (Keyence BZ-X series, Itasca, IL). The positive cells were counted in 5 randomly selected fields in each slide with ImageJ software (National Institutes of Health, Bethesda, MD). Antibodies for DAG1 (CAT# 11017-1-AP) were purchased from Proteintech (Rosemont, USA), Ki67 (CAT#ab16667), CD31 (CAT# 77699) purchased from Cell Signaling Technology and GREM1 (CAT# BS-1475R) purchased from Bioss (Woburn, USA), were respectively used for marking expression in tissue sections.

### Real-time quantitative PCR (RT-qPCR)

RT-qPCR was performed according to our previous report ^1^. Briefly, total RNA was extracted from cells or homogenized tissues using TRIzol reagent (Millipore Sigma, Burlington, MA, USA). Pure RNA was converted to cDNA using the High-Capacity cDNA Reverse Transcription kit (Applied Biosystems, Foster, CA). qPCR was performed with Quant Studio 3 Detection System (Thermo Fisher Scientific, Waltham, MA) in a 20 μl reaction mixture containing SYBR Green I (Applied Biosystems, Foster City, CA, United States). Gene expression was standardized with housekeeping genes and further analyzed using the 2^−ΔΔCT^ method. All primers were synthesized by Thermo Fisher Scientific (Skokie, IL) and their sequences are shown in Table S2.

### Western blotting

T-PER tissue Protein Extraction Reagent was added to about 10mg tissue and homogenized with an electric homogenizer (Fisherbrand™ 150 Handheld Homogenizer Motor). For cells grown on culture dishes; ice-cold PBS was used to wash cells before being lysed in cell lysis buffer (Pierce Biotechnology, Rockford, IL), which contains a protease inhibitor mixture (Pierce, CAT#A32959, Rockford, IL, USA). Lysate was kept on ice for 30 min and centrifuged at 12,000 × g for 10 min at 4°C. The supernatant was boiled with 4× Laemmli sample buffer (BIO-RAD CAT#1610747) containing 5% 2-mercaptoethanol (Gibco, CAT#21985-023, Grand Island, USA) and loaded onto an SDS-polyacrylamide gel. The gel was transferred onto iBlot polyvinylidene difluoride (PVDF) membrane (Invitrogen, Thermo Fisher Scientific). PVDF membranes were incubated overnight with primary antibodies at different recommended dilutions. The membranes were correspondingly incubated with Goat or horse anti-rabbit/Mouse IgG at room temperature for 1 hour. Finally, the protein bands were detected using SuperSignal West Pico PLUS Chemiluminescent Substrate (Thermo Scientific, Rockford, IL, USA) and imaged, by Amersham Imager 600 (GE Healthcare Bio-Sciences AB, Sweden). This protocol is consistent with method used in our previous paper ^1^.

### Colony formation assay

About 200 cells were seeded per well in a 6-well plate. 7 to 10 days later, cells were rinsed with PBS, fixed with glutaraldehyde (6.0% v/v), and stained with crystal violet (0.5% w/v)^21^ for photography and colony counting as we did before ^1, 22^.

### Mice

Six to eight weeks old male C57BL/6 mice were purchased from Jackson Laboratory (Bar Harbor, ME). 7-9 weeks old NOD.Cg-Prkdcscid Il2rgtm1Wjl/SzJ (NSG) mice were selected from our breeding colonies and used for subsequent experiments. All experiments with mice were performed under protocol approved by the Institutional Animal Care and Use Committee (IACUC) at the University of Connecticut Health Center. All mice received humane care according to the criteria outlined in the “Guide for the Care and Use of Laboratory Animals”.

### Orthotopic PDAC model development

Using our established protocol ^23^, suspension of KRAS^G12D^ or Panc02 mouse PDAC cells in PBS containing 15% Matrigel was made. Next, these cells were seeded into the pancreas tail of the wild type C57BL/6 mice. Specifically, each mouse received 5 x 10^4^ cells and euthanized on day 21. The stable cells carrying vector lentivirus were respectively used for controls. At the endpoint, mice were euthanized, tumors harvested from each mouse were weighed and used for subsequent analysis. Statistical significance was determined by single-factor analysis of variance and validated using the log-rank test. p values of <0.05 were considered significant.

### Subcutaneous tumor development

To establish subcutaneous models of mouse, mouse Kras^G12D^ cell line was suspended in PBS containing 15% Matrigel and grafted subcutaneously in C57BL/6 mice. Each mouse received 0.5 million cells. Tumor volume was measured throughout the experiment. Similar approach was employed to establish the subcutaneous model of human PDAC by injecting human ASPC1 cell into NSG mice.

### AAV8-DAG1 treatment

To evaluate the therapeutic value of AAV8-DAG1 therapy, subQ tumor model was established in C57BL/6 and NSG mice with KRAS^G12D^ and ASPC1 cell lines respectively. At an average tumor volume of 50 mm^3^, each mouse received a single dose of 5 x 10^11^ vg of recombinant AAV8-DAG1 therapy via an intratumoral injection. KRAS^G12D^-induced subQ tumor, which represents a mouse PDAC model, was treated with recombinant virus capable of delivering mouse DAG1 into the tumor while ASPC1-induced tumor was treated with AAV8-hDAG1 therapy. AAV8-EGFP at the same dose was administered as control. Tumor volumes were measured throughout the experiment; mice were euthanized and tumors were harvested on day 32 and 42 in mouse and human PDAC respectively.

### Bulk RNA sequencing

Total RNA was extracted from DAG1-KD KRAS^G12D^ cells using TRIzol reagent, as previously described ^1^. These samples were submitted to the Center for Genome Innovation at the University of Connecticut for bulk RNA sequencing. Downstream analyses were performed with the assistance of the Computational Biology Core Facility at the University of Connecticut Health Center.

### Single-nucleus RNA sequencing

6 Normal pancreas, 8 pancreatitis, and 14 PDAC samples (treated and untreated) of consented patients were obtained postoperative from the pathologist at Massachusetts Hospital. High-quality SnRNA-Seq profiles were obtained from the sample according to a previously described method ^24^

### Statistical analysis

Statistical significance between groups was determined using one-way ANOVA (≥ 3 groups) followed by recommended correction with Tukey’s multiple comparison test or one-tailed or two-sided Mann–Whitney test (two groups) with GraphPad Prism software (version 8.3.0, GraphPad Software, La Jolla, CA). Data are represented as mean ± standard deviation (SD). A p-value of less than 0.05 was considered a significant difference.

## Results

### DAG1 expression progressively diminishes during the initiation and progression of PDAC

DAG1 expression is profound in pancreatic acinar cells. Other cell-types including ductal and stellate cells also showed marked expression of DAG1 in normal human pancreas (Fig 1A). However, its exact role in the etiopathogenesis and pathophysiology of PDAC is poorly explored. To understand this role, we performed survival analysis on publicly available data of 1891 patients using Kaplan-Meier plotter. Our analysis showed that high expression of DAG1 positively correlated to favorable overall survival. Additionally, the median survival of high expression cohorts is 19.87 months compared to 16 months in low expression cohorts (Fig 1B). This data suggests that DAG1 expression may be critical to disease outcomes during progression. Immunohistochemistry (IHC) staining revealed significantly diminished expression of DAG1 in early-to-mid stage PDAC while late stage showed further diminished expression (Figs 1C, G, & H). In mouse Kras^G12D^ Trp53^R172H^ Ptf1/p48-Cre (KPC) spontaneous pancreatic cancer model, temporal assessment showed progressive loss of Dag1 expression. At around 5 weeks of age, the pancreatic acinar architecture is predominantly preserved and the expression of Dag1 is markedly high. With the beginning of stromal/ductal remodeling, the expression of Dag1 starts to show obvious decline at around week 9. Advanced pancreatic intraepithelial neoplasia (PanIN) is established by week 17. During this time, obvious acinar-to-ductal metaplasia further exacerbates loss of acinar structure culminating in further decrease in Dag1 expression. By week 23, there is a significant loss of Dag1 expression compared to any prior week due to substantial architectural disruption and prominent desmoplastic reaction, and invasion (Fig 1D). Importantly, the expression of Dag1 is significantly low in advanced disease compared to normal pancreas (Fig 1E & F). Transcriptomic analysis from mice PDAC showed significant reduction in DAG1 mRNA expression compared to wild type mice and a trending decrease in human PDAC relative to normal tissues (Figs 1I & J). Further, DAG1 levels in PDAC and non-PDAC patients’ blood were evaluated. ELISA assay demonstrated a slight reduction of DAG1 expression in PDAC relative to non-PDAC sera (Fig 1K). Overall, these findings suggest a negative correlation between DAG1 expression and PDAC progression and staging.

**Figure 1.**
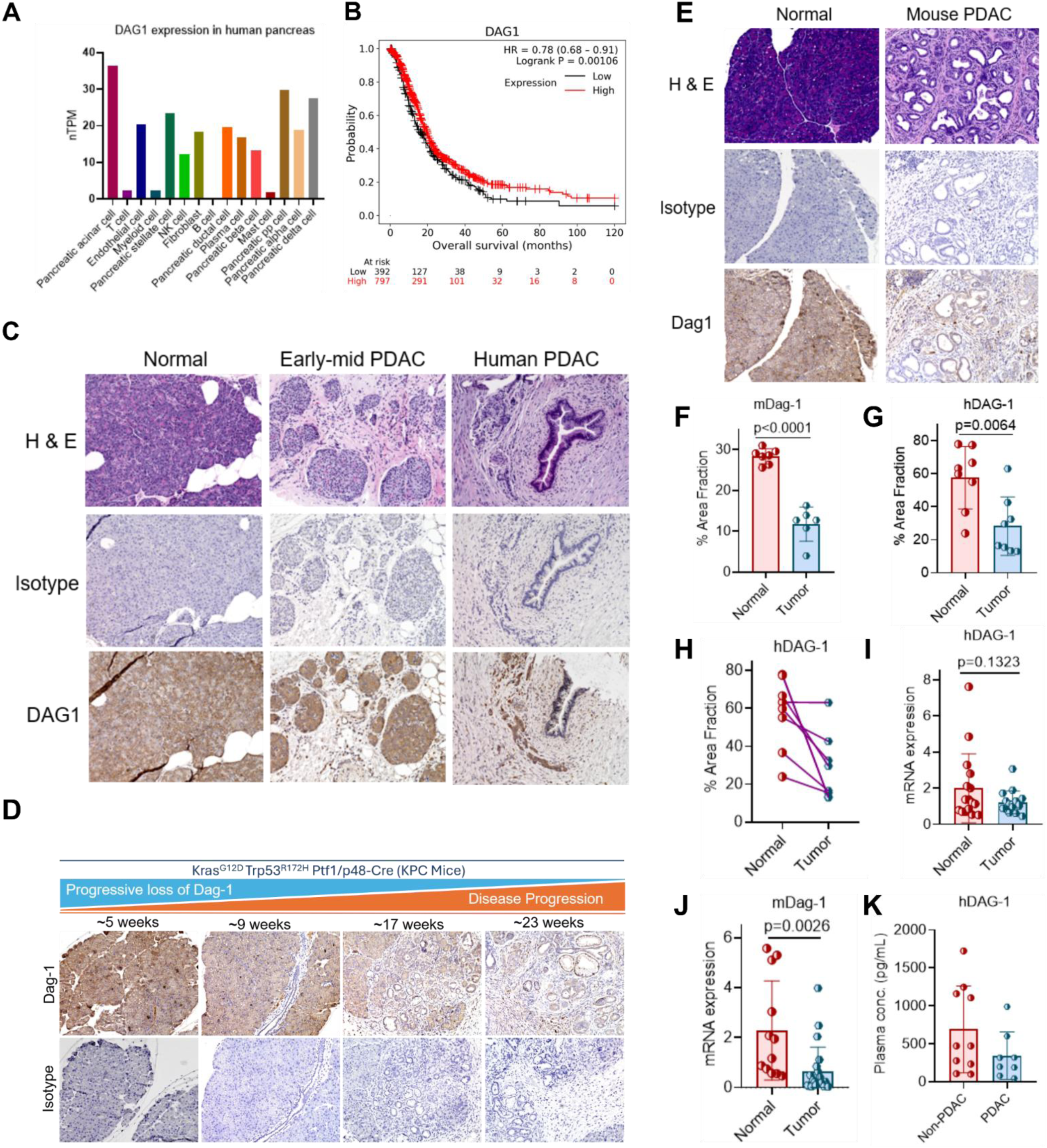
DAG1 expression progressively diminishes during the initiation and progression of PDAC. (A) Cell-type specific distribution of DAG-1 in normal pancreas. DAG1 nTPMs data were sourced from human protein atlas and its expression profile across different cells were plotted. (B) Kaplan-Meier Survival Curve. Survival analysis and DAG1 expression was correlated in 1891 pancreatic cancer patients using the Kaplan-Meier plotter. (C) IHC detection of DAG1 expression in human PDAC. Tissue sections were prepared from PDAC tumors resected from human. Correspondingly, sections were stained with H&E, rabbit IgG isotype antibody, and rabbit polyclonal dystroglycan-1 antibody. (D) IHC analysis of temporal DAG1 expression. Tissue sections were made from tumors resected from KPC mice at different stages of life and DAG1 expression was determined by IHC. (E) IHC analysis of Dag1 expression in mouse PDAC. As described in (D), tissue sections of mouse PDAC was stained to determine DAG1 expression. (F & G). Comparison of DAG1 expression between normal and PDAC tissues. Accumulated data of DAG1 percentage staining area comparing normal vs PDAC in human (C) and mouse (E) respectively. (H). Paired-T test analysis of DAG-1 expression in human PDAC. Paired-T analysis was performed to compare DAG1 expression in tumor and distant uninvolved tissue within the same patient’s pancreas. (I & J). RT-qPCR to evaluate DAG1 expression in mouse and human pancreatic tissues. Total RNA was extracted from tissues and reversed to cDNA. DAG1 mRNA level expression was then evaluated in the samples via RT-qPCR. (K). Plasma levels of DAG1 in human PDAC and non-PDAC patients. DAG1 plasma levels in PDAC/IPMN and non-PDAC (patients with serous cystoadenoma and cysts) patients were determined by enzyme-linked immunosorbent assay (ELISA)

### Restoring DAG1 exposes a tumor-intrinsic brake on PDAC

Given the significant correlation of DAG1 expression levels to PDAC progression and staging, we explored its critical role in PDAC cellular events and *in vivo* tumorigenesis. To investigate whether DAG-1 anchors a profound tumor-suppressive program in PDAC, we employed functional genomic approach to induce DAG1 overexpression (OE) and knockdown (KD) in mouse KRAS^G12D^ and panc02 cell lines. Specifically, cells were transduced with lentivirus particles expressing Dag1 or shRNA. Transcriptomic analysis and western blotting probe were performed to validate DAG1 overexpression (DAG1 OE) or knockdown (KD) in Kras and panc02 cells (Figs 2A-D, S2 A & B). Clonogenic assay demonstrated that DAG1 OE suppressed colony formation in mouse KRAS^G12D^ cells (Fig 2E), while DAG1 KD showed no significant difference compared to control (Fig 2F). This result is also consistent in mouse panc02 cell line (Figs S2C & D). To evaluate the role of DAG1 *in vivo*, orthotopic PDAC tumors were initiated in C57BL/6 mice via intra-pancreatic inoculation of stable KRAS^G12D^ cells with DAG1 OE or control (Fig 2G). Macroscopic evaluation of harvested tumors 21 days post-inoculation revealed marked reduction in tumor sizes derived from DAG1 OE cells compared to control (Fig 2G), suggesting the intrinsic tumor-suppressive capability of DAG1. Previously, we demonstrated that ABTB2 knockout in PDAC cells confer aggressive proliferation phenotype on this cell^1^. However, tumors derived from DAG1-overexpressing ABTB2 KO PDAC cells showed significant reduction compared to control (Fig 2H). This result suggests the ability of DAG1 to quell the aggressive growth of ABTB2 KO. Put together, our findings demonstrate that gain of DAG1 function profoundly impacts tumor growth thus underscoring its pivotal role in PDAC progression.

**Figure 2.**
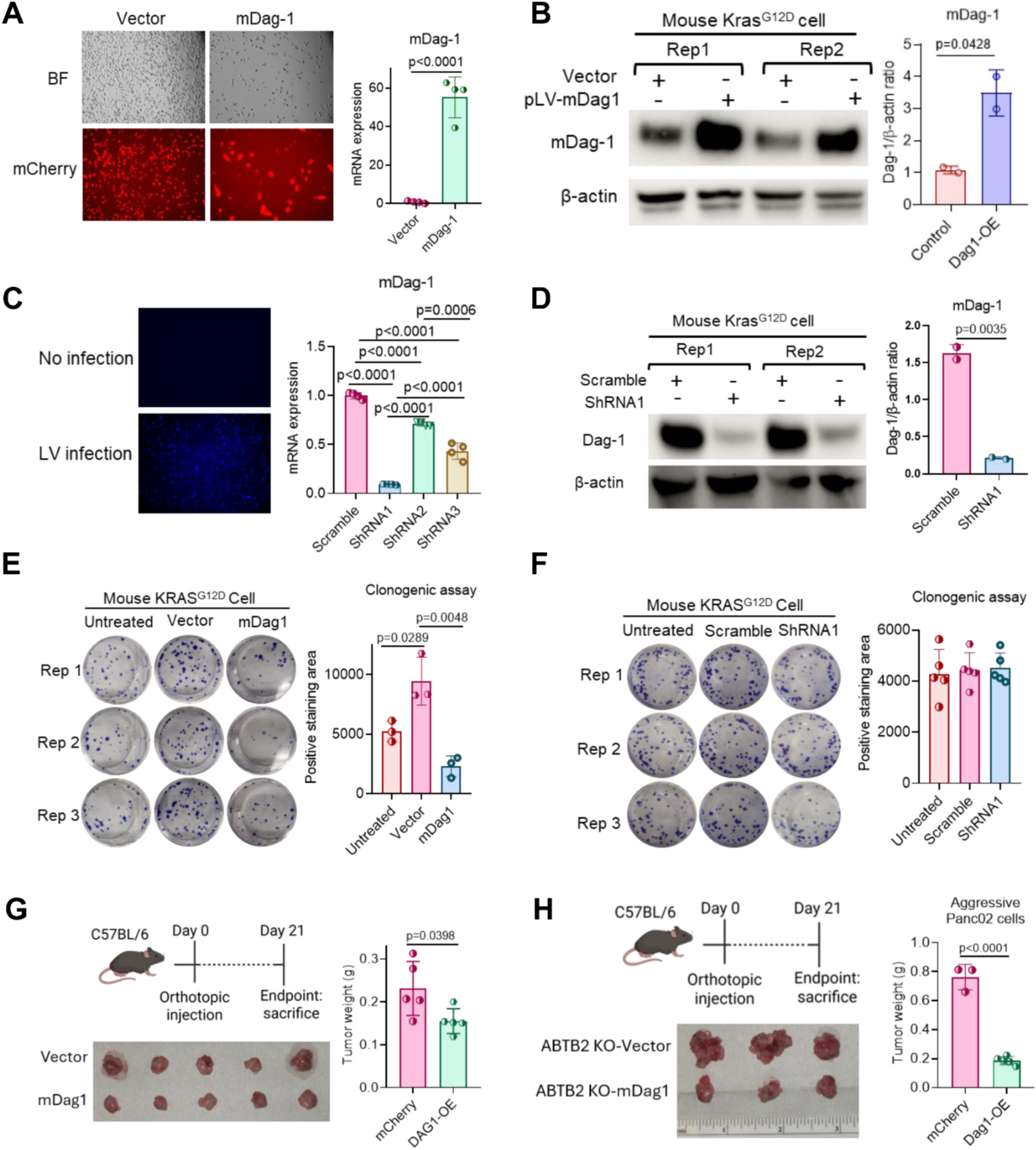
Restoring DAG1 exposes a tumor-intrinsic brake on PDAC. (A &B) Generation of KRASG12D stable cell with DAG1 overexpression. DAG1 lentivirus particles were transduced in mouse KRASG12D cell line. After 48 hours, cells were sub-cultured at a low density and monoclonal cells with stable DAG1 expression were selected with antibiotics. The clones were subsequently expanded. DAG1 expression was tracked by mCherry expression and validated at mRNA level by qPCR (A) and protein level by western blotting (B). (C&D). Generation of KRASG12D stable cell with DAG1 knockdown. DAG1-targeting shRNA lentivirus particles were utilized to infect KRASG12D cell line as described in (A&B). DAG1-specific shRNA expression was monitored by TagBFP2 expression. DAG1 knockdown was confirmed at transcript level by qPCR (C) and protein level by western blotting (D & E) Impact of DAG1 OE and KD on colony formation. KRASG12D cells with DAG1 OE or DAG1 KD were seeded into 6-well plates at a density of 200 cells per well and cultured for 7 or 10 days, then the cells were fixed with 6% v/v glutaraldehyde and stained with 0.5% w/v crystal violet. The colonies of KRASG12D cells with DAG1 OE (E) and DAG1 KD (F) were imaged and counted. (G & H). Orthotopic PDAC development. Orthotopic PDAC-bearing mice were developed in wild type C57BL/6 mice through intra pancreas inoculation with DAG1 OE KRASG12D cells or its aggressive variant, defined by ABTB2-KO (5 x 104 cells/mouse). After 21 days, mice were sacrificed, macroscopic photographs were acquired and tumor size was measured.

### Tumor-specific delivery of AAV8-mDAG1 therapy quells proliferation and vascularization in Mouse PDAC

Our *in vitro* and *in vivo* studies provided compelling evidence that supports the potential tumor quelling capability of DAG1; therefore, we explored its therapeutic value in PDAC treatment. By leveraging our previous strategies ^1^, we constructed a recombinant AAV8-mDAG1 virus under the control of COX2 minimal promoter. While AAV8 tropism to the pancreas is not new ^25^, intravenous and intraperitoneal administration of AAV8-EGFP did not significantly accumulate in PDAC. However, AAV8 tropism to the liver was markedly high (Fig S3). Due to low biodistribution of AAV8 to the pancreas, subcutaneous (subQ) PDAC model and intratumoral administration approach were employed in this study. Thus, a subQ tumor model was developed by subcutaneously grafting KRAS^G12D^ cell line into C57BL/6 mice. At an average tumor volume of 50 mm^3^, mice were randomized into 5 groups, and intratumor administration of therapies were initiated. Each group received at least PBS or AAV8-EGFP (5 x 10^11^ vg/mouse) or AAV8-mDAG1 (5 x 10^11^ vg/mouse) or 5FU (25mg/Kg). Tumor growth was monitored at regular intervals by measuring tumor size until day 32 (Fig 3A). Compared to AAV-EGFP and PBS, both AAV8-mDAG1 and 5FU monotherapies significantly decreased tumor volume by day 23 with a sustained effect from day 27 to day 32. Although not significant, the combination of 5FU and AAV8-mDAG1 further reduced tumor volume by day 32 (Fig 3B). Macroscopic evaluation and tumor weight measurements at the end point further validated these findings (Figs 3C & 3D). IHC staining confirmed that AAV8-mDAG1 or 5FU treatments significantly enhanced the expression of DAG1 in subQ tumors. Combination of both therapies produced a synergized expression of DAG1 (Figs 3E & F), suggesting that augmentation of DAG1 expression bolstered the tumor-suppressive effect of DAG1 in the subQ tumors. Importantly, AAV8-DAG1-treated tumors showed significant reduction in Ki67 and CD31 expression as identified by IHC analysis (Figs 3E, G, & H), thus, suggesting that DAG-1 suppressive capacity is marked be diminished proliferation and vascularization of the subQ tumors. Together, AAV8-DAG1 therapy elicits durable therapeutic effects on mouse PDAC tumors via the suppression of tumor cell proliferation and inhibition of vascularization.

**Figure 3.**
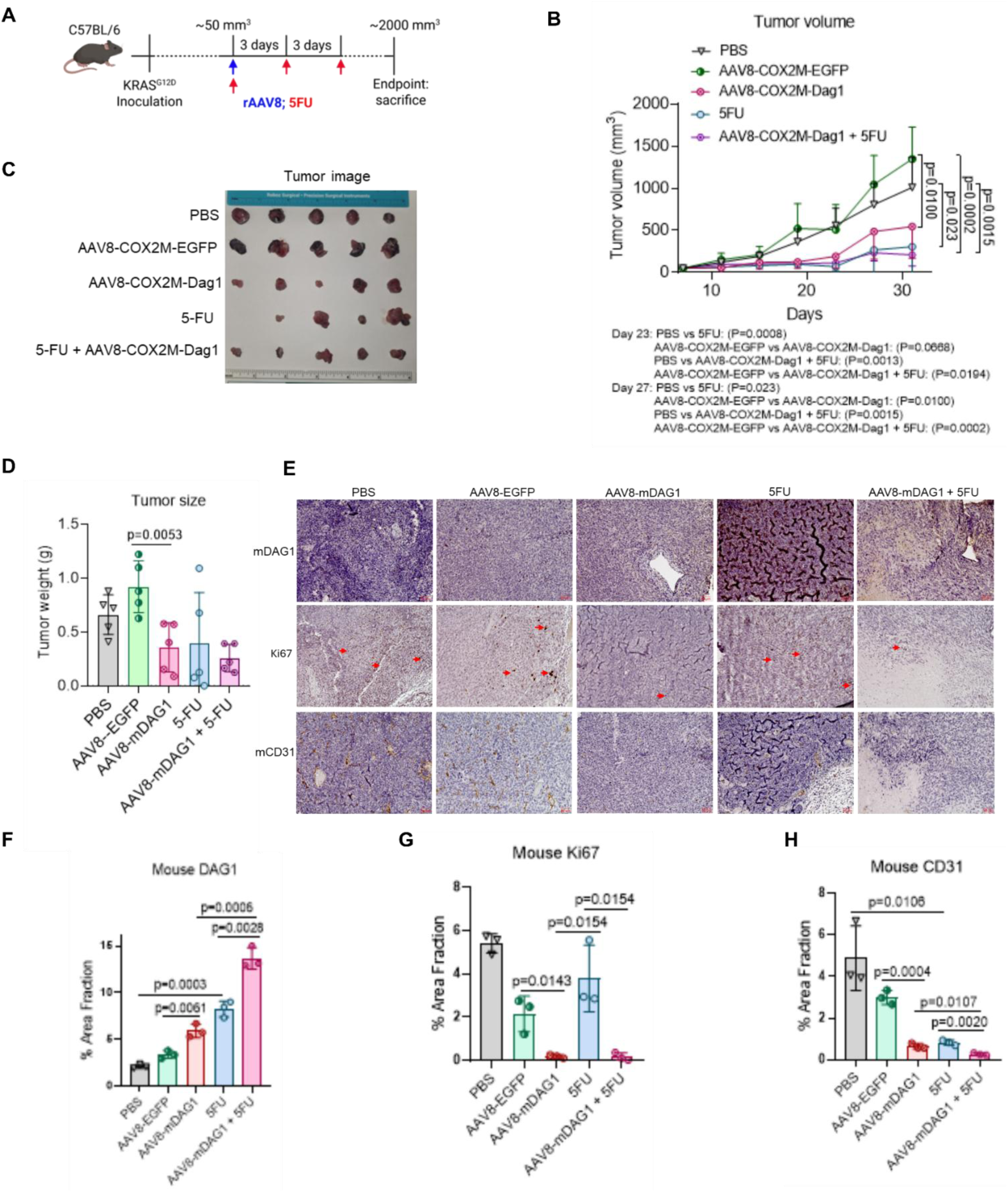
(A) Tumor establishment and recombinant AAV8 administration schedule. Mouse Kras^G12D^ cell line suspended in 15% Matrigel was subcutaneously grafted into the left flank of 8 weeks old C57BL/6 male mice. At an average tumor volume of 50mm^3^, mice received a single dose of 5 x 10^11^ vg/mouse of rAAV8-DAG1 virus or 5FU every 3 days or its combination. PBS or rAAV8-EGFP virus were used as controls. (B) Tumor volume determination. Tumor volume were measured throughout the duration of the experiment with Vernier Caliper at the intervals indicated. (C&D) Tumor weight determination. Mice were euthanized on day 32 and tumors were harvested. Macroscopic image were taken (C) and tumor weight were represented graphically to compare size among groups. (E–H) IHC detection of DAG1 expression, and proliferation and vascularization markers. Tumor tissues were processed, sectioned, and stained with antibodies against DAG1, Ki67, and CD31. Positive staining areas were quantified by ImageJ software and represented graphically in (F, G, & H).

### Tumor-specific delivery of AAV8-DAG1 therapy quells proliferation and vascularization in human PDAC

To demonstrate the therapeutic prowess of AAV8-DAG1 in human PDAC model, we established subQ model of human PDAC by subcutaneously grafting ASPC1 cell line suspended in PBS containing 15% Matrigel into NOD.Cg-Prkdc^scid^ Il2rg^tm1Wjl^/SzJ (NSG) mice. Consistent with our previous strategy, group randomization and intratumoral administration of therapies commenced when tumors reached an average volume of 50 mm^3^. Each group received 5FU (25mg/kg) or AAV8-DAG1 (5 x 10^11^ vg/mouse) or its combination. PBS and AAV8-EGFP were administered as vehicle controls and tumor growth were monitored until the endpoint of the experiment (Fig 4A). Compared to their controls, AAV8-DAG1 and 5FU monotherapies significantly decreased tumor volume from day 27 to the endpoint on day 42 (Fig 4B). Consistently, macroscopic evaluation and tumor size measurements revealed marked reduction of tumor weights because of AAV8-DAG1 and 5FU treatments, further substantiating these findings (Figs 4C, D, & E). Immunohistochemistry assessment confirmed significantly higher expression of DAG1 following AAV8-DAG1 treatment or when combined with 5FU (Figs 4F & G). This result suggests that the PDAC cell-intrinsic restoration of DAG1 expression drives a critical cellular event underlying the marked tumor suppression in treated groups. Through IHC analysis, we also confirmed significant reduction in Ki67 and CD31 expression caused by AAV8-DAG1 and 5FU therapies (Figs 4F, H, & I). Overall, consistent with mouse PDAC, these findings demonstrate the potential therapeutic value of DAG1 in human PDAC by suppressing tumor growth, inhibiting proliferation, and attenuating vascularization.

**Figure 4.**
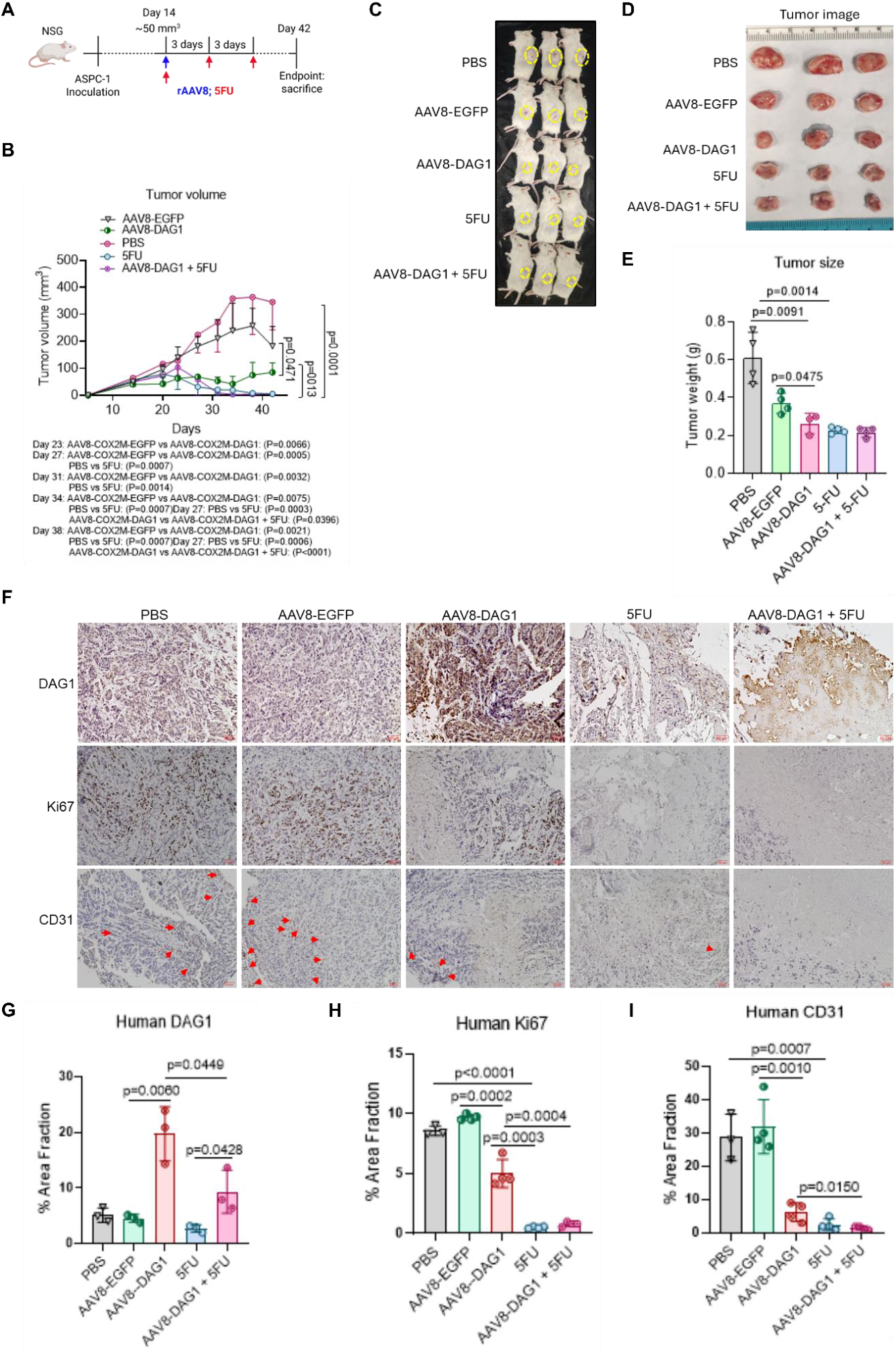
hDAG1-encoding AAV8 therapeutically suppresses human PDAC. (A) Tumor establishment and recombinant AAV8 administration schedule. Human ASPC1 cell line suspended in 15% Matrigel was subcutaneously grafted into the left flank of about 10 weeks old NSG male mice. At an average tumor volume of 50mm^3^, mice received a single dose of 5 x 10^11^ vg/mouse of rAAV8-DAG1 virus or 5FU every 3 days or its combination. PBS or rAAV8-EGFP virus was used as controls. (B) Tumor volume determination. Tumor volumes were measured throughout the duration of the experiment with Vernier Caliper at the intervals indicated. (C-E) Tumor weight determination. Mice were euthanized on day 42 and tumors were harvested. Macroscopic images were taken before (C) and after tumor harvesting (D). Tumor weights were represented graphically to compare size among groups (E). (F–I) IHC detection of DAG1 expression, and proliferation and vascularization markers. Tumor tissues were processed, sectioned, and stained with antibodies against DAG1, Ki67, and CD31. Positive staining areas were quantified by ImageJ software and represented graphically in (G, H, & I).

### GREM1 is a key DEG in DAG1-modulated cell and inversely correlates to its expression

To this end, we have functionally defined DAG1 as a critical suppressive factor in PDAC. Data from our functional genomic studies and AAV8-based therapeutic evaluation consistently demonstrated significant tumor regression as a result of DAG1 upregulation. However, the mechanisms underlying this robust tumor-suppressive program have not been reported. To fill this gap, we extracted total RNA from DAG1-KD Kras^G12D^ cell line and performed bulk RNA sequencing. DEGs analysis revealed array of differentially upregulated genes in DAG1-KD cells including GREM1 (Fig 5A). Gene ontology and gene set enrichment analysis (GSEA) showed collagen fibril organization, extracellular matrix organization, tissue remodeling, and blood vessel morphogenesis, as the top biological processes enriched in DAG1-depleted cells (Fig 5B). We also identified DAG1 and GREM1 genetic perturbations as the key molecular events mediating these biological processes, therefore suggesting the possibility of a DAG1/GREM1 signaling axis. Using qPCR expression analysis, we confirmed that the perturbation of DAG1 expression alters GREM1 expression in KRAS^G12D^ cell and this finding is consistent with our RNA-Seq data and substantiates the DAG1/GREM1 axis (Figs 5A & C). To investigate whether the observed negative correlation between DAG1 and GREM1 expression exists in KPC mice and PDAC clinical scenario, we evaluated the expression of GREM1 in normal pancreas and PDAC by IHC analysis and compare the expression pattern to DAG1 as demonstrated in Fig 1. Our result showed marked upregulation of GREM1 in both mouse and human PDAC relative to normal pancreas (Figs 5D, E, F & G). Interestingly, the expression of GREM1 seems to be entirely absent in normal mouse pancreas (Fig 5D).

**Figure 5.**
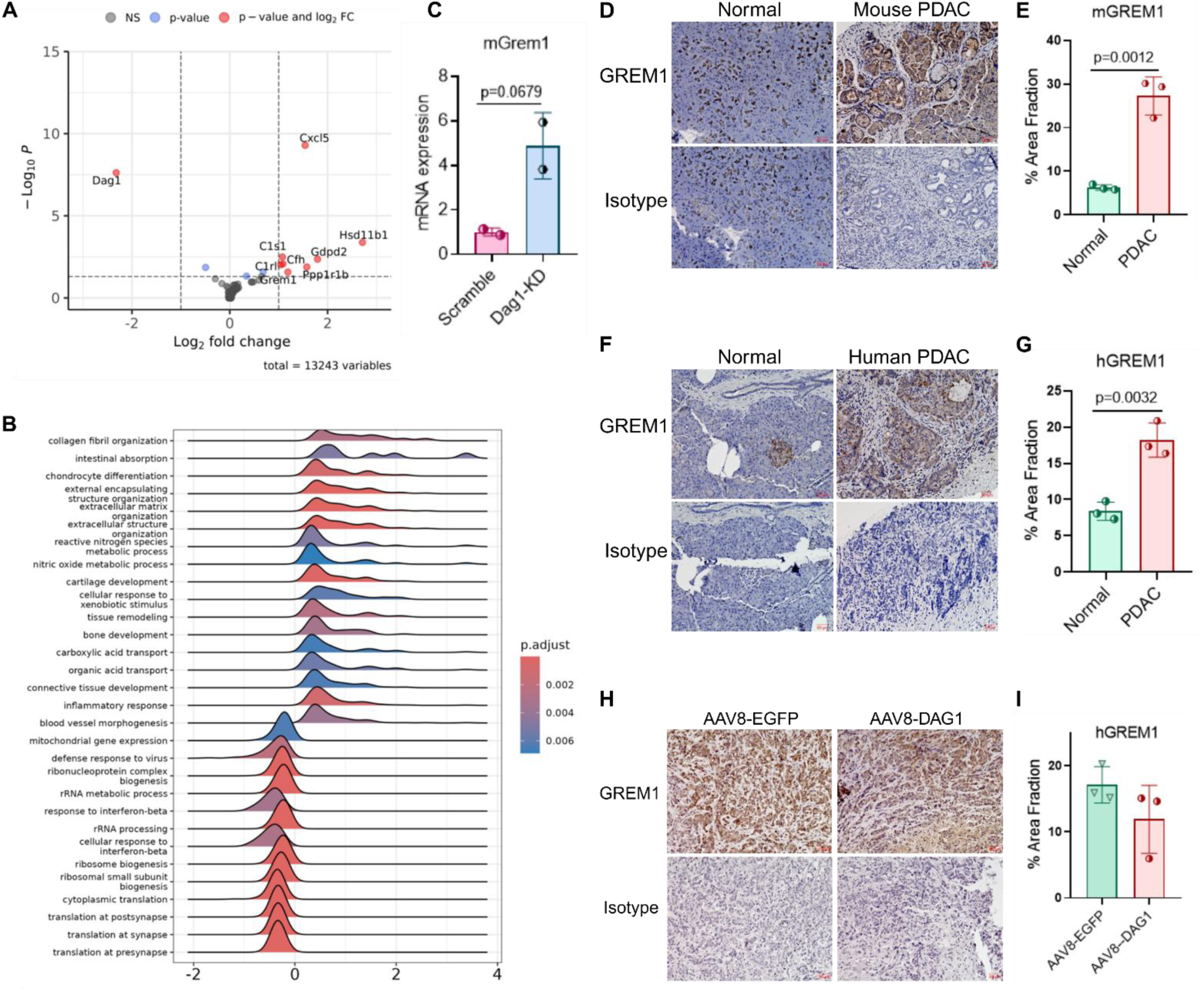
GREM1 is a key DEG in DAG1-KD cell and negatively correlates to its expression. (A) Volcano plot showing differentially expressed genes in DAG1-KD cell compared to control cell. Bulk RNA sequencing and downstream analysis were performed on RNA isolated from DAG1-KD and control KRAS^G12D^ cells. Differentially regulated genes were presented in the volcano plot. (B) GSEA-Ridge plot. Analysis of gene set enrichment were matched to corresponding biological function and presented in the ridge plot. (C) qPCR validation of mGrem1 expression pattern in Dag1-KD cell. Grem1 mRNA level expression was confirmed in Dag-1-KD cell in comparison to the control. (D-G) Immunohistochemistry assessment of human and mice PDAC. IHC analysis showing GREM1 expression in human and mouse PDAC (D & E) as well as the accumulated data showing percentage of stained area (F & G). (H & I) Immunohistochemistry assessment of GREM1 expression in DAG1 therapy-treated tumor bearing mice. Human ASPC1-induced xenograft mice were treated with AAV8-COX2M-DAG1 or control virotherapy intratumorally. Following tumor harvesting, tissue processing, and GREM1 staining, representative IHC image was captured to show GREM1^+^ staining areas (H) and the accumulated data (I).

However, normal human pancreas with little evidence of ductal remodeling showed distinct upregulation of GREM1 expression only in the islet cell (Figs 5F & S5). These results suggest a negative correlation between DAG1 and GREM1 expressions in PDAC. To investigate whether the therapeutic restoration of DAG1 expression and its tumor-suppressive program can profoundly impact GREM1 expression *in vivo*, we performed IHC analysis and stained for GREM1 in AAV8-DAG1 treated tumors. Compared to the control, AAV8-DAG1 therapy slightly suppressed GREM1 expression, suggesting that DAG1-tumor control mechanism may depend on GREM1 suppression; however, further study is needed to validate these findings. Recent studies have shown that CTHRC1^+^GREM1^+^ cancer-associated myofibroblasts (myCAF) exacerbate PDAC TME via epithelial mesenchymal transition (EMT) ^26^. Therefore, we proposed that cell-intrinsic DAG1 expression can inhibit GREM1-regulated invasive programs in PDAC. To test our proposal, we performed transcriptomic analysis of EMT-related gene expression. Our results showed that DAG1 modulation negatively altered Twist, Vimentin, and Snail expression in Kras^G12D^ cell line (Fig S6), suggesting that DAG1 promotes epithelization of PDAC cells. Collectively, our findings identified GREM1 as a key differentially regulated gene in DAG1-modulated cells. GREM1 expression was inversely correlated with DAG1 expression in clinical PDAC samples. Furthermore, therapeutic augmentation of DAG1 *in vivo* resulted in a modest reduction in GREM1 expression, suggesting a potential role of DAG1 in regulating GREM1 during PDAC progression.

### DAG1 perturbation alters gene expression and immune profile in PDAC

Our bulk RNA-seq results uncovered alterations in several immune related gene factors including cytokines and complement proteins (Fig 5A). qPCR analysis confirmed inverse correlation of CXCL5 and C1RL1 gene expression to DAG1 expression (Figs 6 A-D). Gene ontology analysis revealed humoral immune response and complement activation in DAG1-depleted PDAC cells (Fig 6E). However, no prior studies have clearly defined the immune-related function of DAG1 in PDAC context. To investigate whether immune regulation is critical to the tumor-suppressive effects of DAG1, we performed flow cytometry-based profiling of the tumor-immune microenvironment and compared immune functions in Kras^G12D^-induced tumor-burdened C57BL/6 mice treated with AAV8-DAG1 or chemotherapy standard or both. While AAV8-DAG1 administration alone did not significantly promote infiltration of proinflammatory CD80^+^ macrophage, its combination with 5-FU further increased CD80^+^ macrophage frequency in the tumor (Fig 6F & H). However, DAG1 therapy alone markedly suppressed the infiltration of anti-inflammatory CD206^+^ macrophage at a level comparable to 5-FU treatment, and combination of both did not significantly show further decrease (Fig 6G & H). These findings suggest that DAG1 expressions can induce chemotherapy-sensitive TME, bolster proinflammation-dependent antitumor efficacy, and halt infiltration of protumor macrophages. Further, while there is no significant improvement in the infiltration of CD8^+^ T cell, AAV8-DAG1 administration significantly increased the infiltration of CD4^+^ T cell compared to control and 5-FU (Figs I-K) and suppressed the frequency of PD1^+^CD3^+^ T cells compared to control (Figs M & N), suggesting its potential to protect T cell from exhaustion. Overall, our findings defined DAG1 as suppressive factor with capacity to sensitize PDAC tumors to therapy and regulate localized immune function.

**Figure 6.**
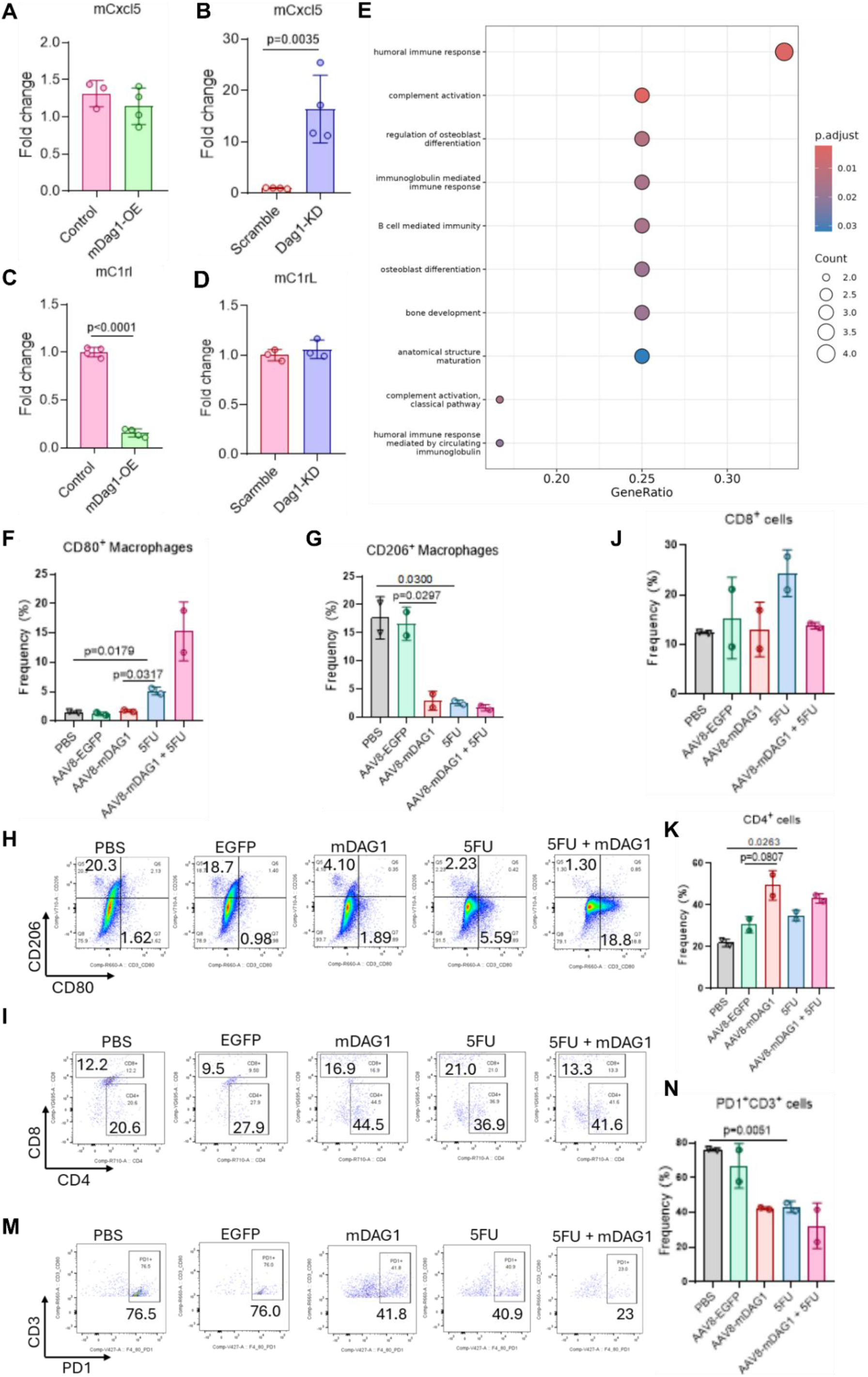
DAG1 modulation alters gene expression and immune cell profile in pancreatic cancer. (A-D) qPCR validation of mCxcl5 and mC1rL expression. Cxcl5 and C1rL mRNA level expressions were confirmed in Dag1-OE and Dag-1-KD cells in comparison to their control respectively. (E) Dot plot. RNA-seq analysis and dot plot showing enriched biological immune function in Dag1-KD. (F-H) Assessment of macrophage phenotype in tumor tissue. Single cell suspensions were prepared from tumor tissue, stained with antibodies against CD11b, F4/80, CD206, and CD80, and analyzed by flow cytometry (H). The accumulated data for CD206+ and CD80+ macrophages were graphed in figures (F) and (G) respectively. (I-N) Flow cytometry assessment of T cell frequency and exhaustion status. Cells were stained with antibodies against CD4, CD8, (I) and PD1 (M). Percentage of CD4 and CD8 frequency were plotted in (J) and (K) respectively. PD1+CD3+ T cells were represented in (N).

### Single-nucleus RNA sequencing confirms DAG1’s correlation to GREM1 and CXCL5 expression

Having shown and validated that GREM1 and CXCL5 are DEGs in DAG1-modulated cells, we further verified the expression profiles of these genes across different states of PDAC progression. Specifically, we performed single-nucleus RNA sequencing of tissues surgically excised from different patients including those with normal pancreas, pancreatitis, treatment naïve PDAC, and neoadjuvant treated (NAT) PDAC. By using cell-type specific lineage biomarker, cells were annotated and major population of interest were labelled (Fig 7A). As normal pancreas transforms into pancreatitis tissues, DAG1 expression in the acinar and ductal cell becomes diminished. Compared to pancreatitis tissue, untreated PDAC shows further decrease in DAG1 expression in both the acinar and ductal cells. Decrease in acinar and ductal cell population were also observed (Fig 7B). However, in these cells, NAT PDAC shows slight increase in DAG1 expressions suggesting that neoadjuvant treatment may facilitate the restoration of acinar and ductal population culminating in improved expression of DAG1. Compared to normal pancreas, the population of fibroblast significantly increased in pancreatitis, further increase was also observed successively in untreated and treated PDAC. Interestingly, DAG1 expression is markedly high in fibroblast of NAT PDAC compared to untreated PDAC or others. While, its expression may be influenced by neoadjuvant-induced tumor remission, the exact role of DAG1 in fibroblast at this critical disease state is unknown. While tumor cell population in normal pancreas and pancreatitis are absent, it shows slight expression of DAG1 in untreated PDAC and NAT PDAC (Fig 7B) suggesting that tumor cells generally express low levels of DAG1 protein. The population of fibroblast cells show distinct expression of GREM1 across the various groups. Notably, compare to normal pancreas, fibroblast cells in pancreatitis showed significantly higher expression of GREM1. Further increase of GREM1 expression is observed in untreated PDAC compared to pancreatitis. However, slight reduction of GREM1 expression is observed in NAT PDAC as compared to untreated PDAC (Fig C-E). This result suggests that fibroblast generally expresses high levels of GREM1 and low expression of GREM1 in normal pancreas may be due to the characteristics low population of fibroblast in normal pancreas. The expression of CXCL5 is not observed in the acinar cells; however, its expression in ductal cells, tumor cells, and fibroblast cells are pronounced. In pancreatic duct and tumor, the expression of CXCL5 in untreated and treated PDAC is higher than normal pancreas and pancreatis (Fig 7F-H), suggesting that CXCL5 expression may be correlated to tumor progression.

**Figure 7.**
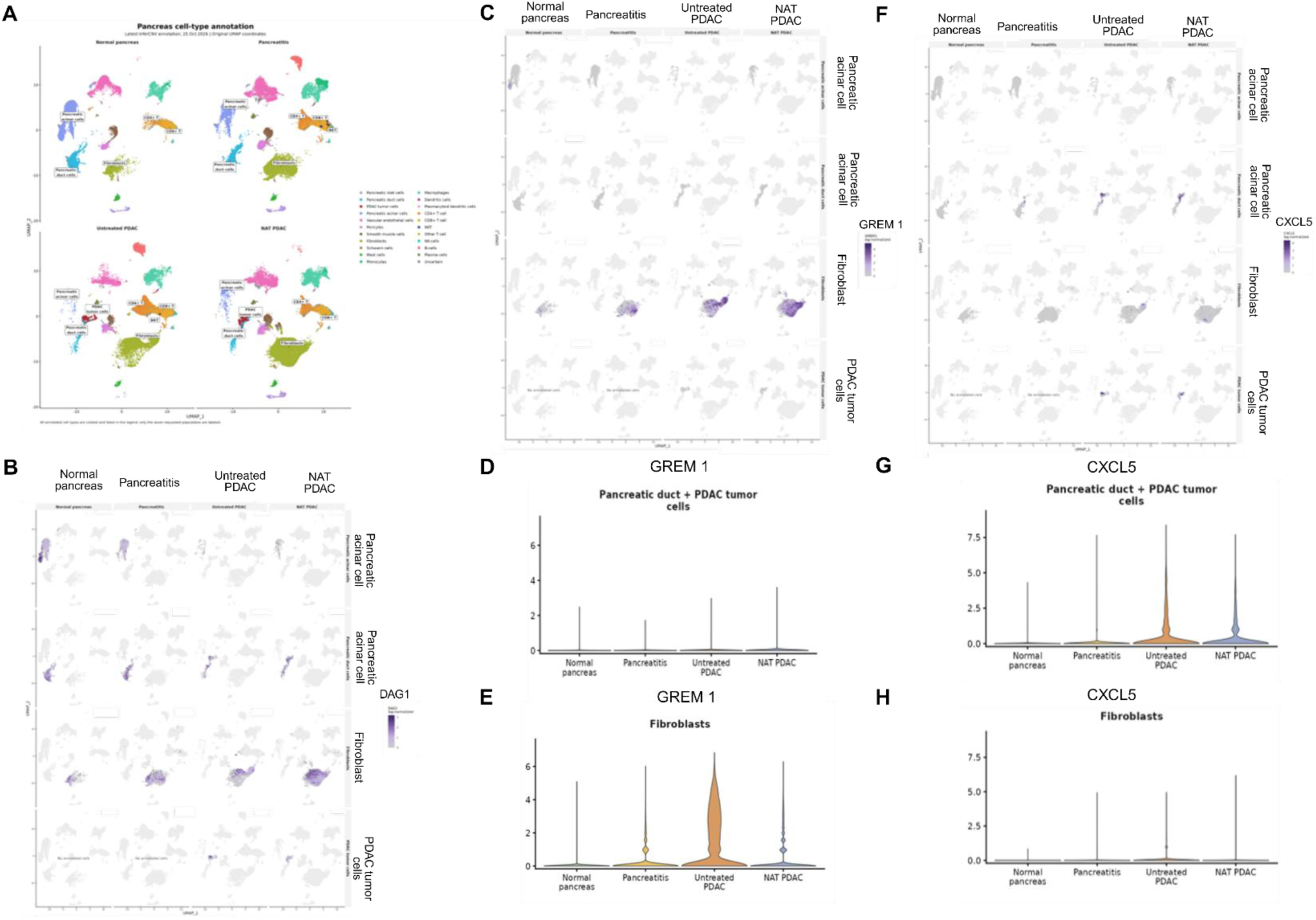
Sn-RNASeq confirms DAG1’s correlation to GREM1 and CXCL5 expression. A. UMAP visualization of annotated cells. Single-cell RNA sequencing data stratified according to cell type. Each color is unique to specific cell-type and cell annotation is based on canonical marker gene expression. B. UMAP plots showing DAG1 expression. The plot shows DAG1 expression across acinar, ductal, fibroblast, and tumor cells in normal pancreas, pancreatitis, untreated pancreatic tumor, and neoadjuvant-treated PDAC tumors. C, D, & E. UMAP and violin plots showing GREM1 expression. GREM1 expression was shown across different cell in different disease state and treatment. F, G, & H. UMAP and violin plots showing CXCL5 expression. CXCL5 expression is shown and similarly described as in figure C-E.

## 4.1 Discussion

Through our comprehensive functional studies hinged on formidable therapeutic approach in clinically relevant PDAC animal models, we defined DAG1 as a critical suppressive factor in PDAC. These findings designate DAG1 as an actionable target, explorable, for the development of novel anti-PDAC targeted therapy with robust clinical benefits. By exploring the DAG1-dependent anti-tumor mechanisms, the key effect of DAG1 on mechanisms driving PDAC initiation and progression will be unraveled, providing more opportunities for the development of novel therapies.

We previously reported the tumor-suppressive potency of ABTB2 and its mechanisms ^1^. In this study, DAG1 was first identified as a downstream gene positively regulated by ABTB2 (Fig S1). Although the expression profile of DAG1 in many cancers have been reported ^8, 11, 14–17^, only 1 recent study identified the role of DAG1 in PDAC initiation. In the study, Huang and colleagues demonstrated that DAG1-KO in KC mice exhibited accelerated dysplasia compared to KC mice with wildtype gene ^18^. Consistent with these findings, our data showed that loss of DAG1 expression in PDAC is associated with high grade dysplasia (Fig 1C-E). Through functional genomic approach, we induced stable knockdown or overexpression of DAG1 in several pancreatic cancer cell lines and established orthotopic tumors from these cells (Figs 2 & S2). Comprehensively, our explorative studies showed that DAG1 expression modulation exerts critical effect on cell proliferation and tumor development (Figs 2 & S2). By employing PDAC cell lines with different mutation burdens, our findings position DAG1 as an unassailable suppressive factor with strong inhibitory potential on PDAC progression.

Using AAV delivery system, we successfully demonstrated the therapeutic value of DAG1 in PDAC. With tropism to several tissues, AAV vectors have been shown to effectively transduce mammalian tissue. It offers low immunogenicity and durable transgene expression, thus rationalizing it as an efficient delivery system^25, 27,28^. Despite its merits, there is no FDA approved AAV-based therapeutics for the treatment of PDAC. However, many studies continue to explore its delivery efficacy in different cancer contexts. We designed the foremost innovative AAV8-DAG1 therapy under the control of tumor-specific COX2 minimal promoter and demonstrated efficient transgene delivery with robust tumor control in mouse and human PDAC. Interestingly, its combination with 5FU, a standard of use anti-PDAC chemotherapy, showed a potential synergistic effect in mouse- and human cell-induced PDAC model (Figs 3 & 4). While several studies have implicated the loss of DAG1 or its aberrant posttranslational modification in different cancer context ^14, 16, 18^, no prior studies have explored the therapeutic value of DAG1 restoration in different cancer types. Our finding provides the first evidence that demonstrated the therapeutic value of DAG1 in PDAC preclinical model and suggests an avenue for the clinical translation of a novel target therapy with robust clinical benefit for PDAC patients.

Mechanistically, we identified key molecules that are differentially expressed in DAG-1-depleted cells. Among them is GREM1, an antagonist of bone morphogenic protein (BMP), which regulates PDAC cellular heterogeneity ^19^ and epithelial-to-mesenchymal transition ^29^. Emerging evidence suggests that GREM1 could function as a serum diagnostic marker and potential therapeutic target in PDAC ^30^. However, no study has investigated the correlation between DAG1 and GREM1. As unraveled in our RNA-sequencing studies (Fig 5A), our validation study established a negative correlation between DAG1 and GREM1 in mouse and human PDAC tissue (Fig 5C-G). As DAG1 expression diminishes due to ductal cell remodeling and loss of acinar architecture that prepares the tissue for invasion, we reasoned that GREM1 expression increases conversely and play critical role in the development of desmoplastic tumor microenvironment. In addition, our single-nucleus RNA sequencing showed that fibroblast expresses high level of GREM1 in PDAC cells. Due to diminished fibroblast population in normal pancreas, the expression of GREM1 in normal pancreas is markedly low (Fig 7C-E). Therapeutic restoration of DAG1 led to significant tumor suppression and a modest decrease in GREM1 expression (Fig 5H & I). Similarly, single nucleus-RNA sequencing analysis showed slight reduction of GREM1 expression following a neoadjuvant treatment compared to untreated PDAC (Fig 7E). These findings suggest that the DAG1-tumor suppressive effect may depend directly on its capability to suppress GREM1. However, ingenuity pathway analysis (IPA) of our RNA-seq data revealed UCP1 and APOE as genes sandwiching the interactive hub of DAG1 and GREM1, suggesting that DAG1-mediated regulation of GREM1 may occur through an indirect cascade (Fig S7).

The role of DAG1 in immune modulation is largely unknown. In mouse experimental autoimmune encephalomyelitis (EAE), cleavage-dependent ablation of DAG1 was associated with leukocyte extravasation^31^. RNA-seq analysis and validation study showed CXCL5 and C1rL alteration in DAG1-modulated cell (Figs 6A-D), suggesting the ability of DAG1 to suppress the protumor activities of CLXL5. This chemokine has been reported to mediate immune evasion ^32^, promote therapeutic resistant ^33^, and upregulate PD-L1 suppression in TAM and tumor ^34^. In pancreatic cancer, depletion of tumor-intrinsic CXCL5 expression enhanced T cell infiltration and response to anti-PD1 therapy ^35^. Compared to normal pancreas, our single-nucleus-RNA sequencing showed that the expression of CXCL5 is increased in untreated PDAC (Fig 7G) and the expression of DAG1 follows an opposite trend (Fig 7B). Given the role of CXCL5 in PDAC progression and its inverse correlation to DAG1 expression, we proposed that therapeutic restoration of DAG1 can suppress CXCL5 activities, TAM recruitment, and improve T cell infiltration. Interestingly, our data showed that AAV8-DAG1 promoted M1 macrophage polarization, increased T cell infiltration, reduced T cell exhaustion, and improved response to chemotherapy (Figs 6F-N). Conclusively, these far-reaching functional characterizations and extensive therapeutic studies have signified DAG1 as a critical PDAC factor capable of suppressing tumor growth through the inhibition of GREM1-dependent oncogenic program and modulation of intrapancreatic immunity. This therefore highlights the promising therapeutic value of DAG1 and opportunity for the development of innovative anti-PDAC therapy.

## Notes

### Competing Interest Statement

The authors have declared no competing interest.

