## Supplementary data for "Dystroglycan-1 (DAG-1) restoration suppresses pancreatic cancer and remodels the tumor microenvironment"

### Supplementary Figures

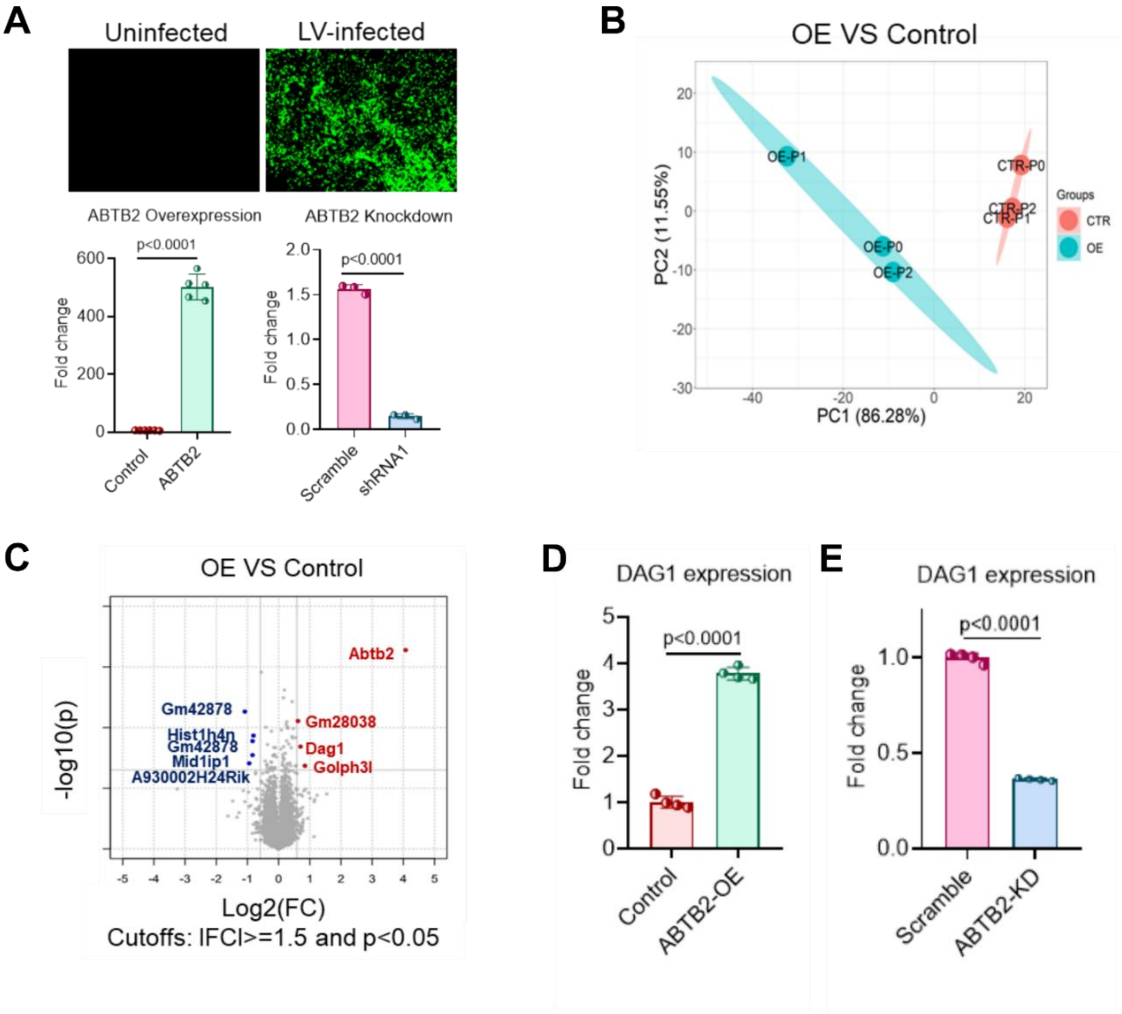


**Figure S1. ABTB2 regulates the expression of DAG1 in $KRAS^{G12D}$ cell line.** (A) Transduction and validation of $KRAS^{G12D}$ stable cells with ABTB2 overexpression or knockdown. Stable cells were generated by infecting the mouse $KRAS^{G12D}$ cell line with ABTB2 overexpression lentivirus, pLV[Exp]-EGFP/Neo-EF1A>FLAG/mAbtb2 or ABTB2 knockdown virus, pLV[shRNA]-EGFP:T2A:Neo-U6>mAbtb2. The upper panel illustrates GFP expression as a qualitative distinction between lentivirus-infected and uninfected cells. Total RNA was extracted and reversed to cDNA. ABTB2 overexpression and knockdown were validated by RT-qPCR (lower panel). (B) Comparison of transcriptomic profiles between ABTB2-OE stable cells and vehicle control cells. Total RNAs from both cell types were extracted for mRNA sequencing, and the transcriptomes’ directional variability was assessed in a two-dimensional analysis. C) Volcano plot illustrates the differentially expressed genes between ABTB2-OE cell lines and vector control. DAG1 and other genes in red are upregulated genes, whereas those in blue indicate downregulation in ABTB2-OE compared to vector control. (D&E) qPCR validating the correlation in mRNA expression between ABTB2 and DAG1. DAG1 expression was validated in ABTB2-OE and ABTB2 KD $KRAS^{G12D}$ cells relative to their controls respectively.

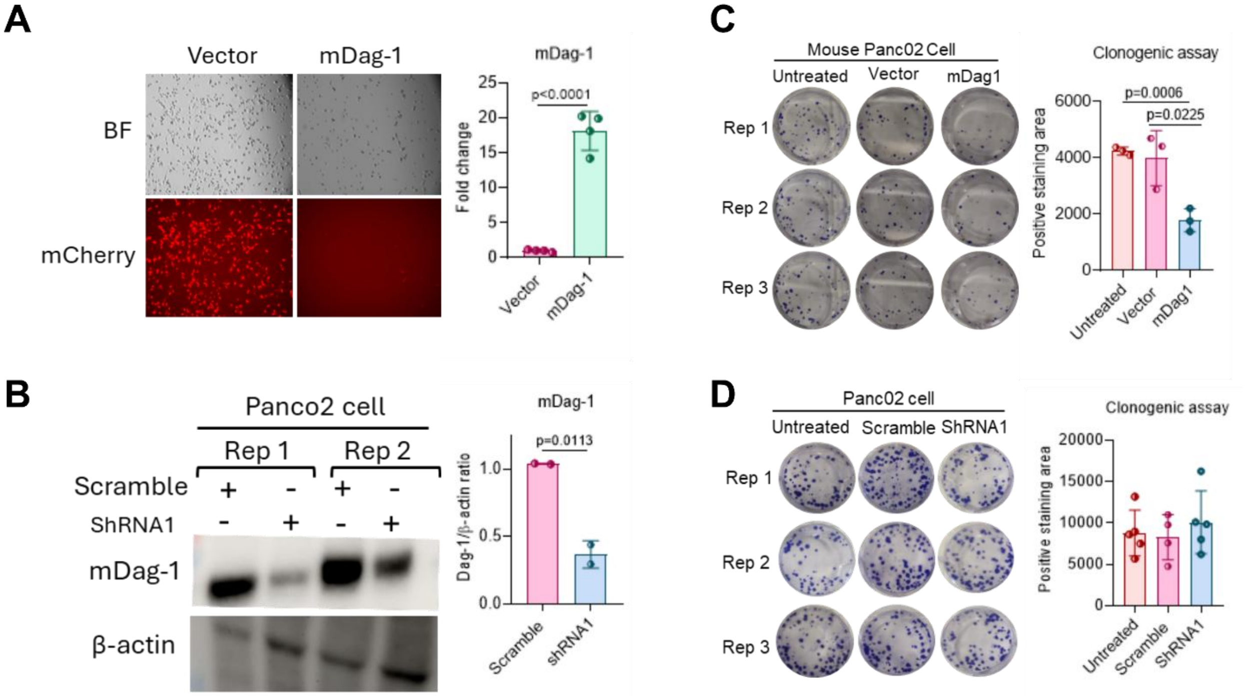


**Figure S2: DAG1 expression in panco2 and impacts proliferation.** (A &B) Generation of Panc02 stable cell with DAG1 overexpression or knockdown. DAG1 overexpression lentivirus particles or shRNA targeting DAG1 were transduced in mouse panc02 cell line. After 48 hours, cells were sub-cultured at a low density and monoclonal cells with stable DAG1 expression or knockdown were selected with antibiotics. The clones were subsequently expanded. DAG1 expression was tracked by mCherry expression and validated at mRNA level by qPCR (A), while DAG1 knock down was confirmed at protein level by western blotting (B). (C & D) Impact of DAG1 OE and KD on colony formation. Panc02 cells with DAG1 OE or DAG1 KD were seeded into 6-well plates at a density of 200 cells per well and cultured for 7 or 10 days, then the cells were fixed with 6% v/v glutaraldehyde and stained with 0.5% w/v crystal violet. The colonies of panc02 cells with DAG1 OE (C) and DAG1 KD (D) were imaged and counted.

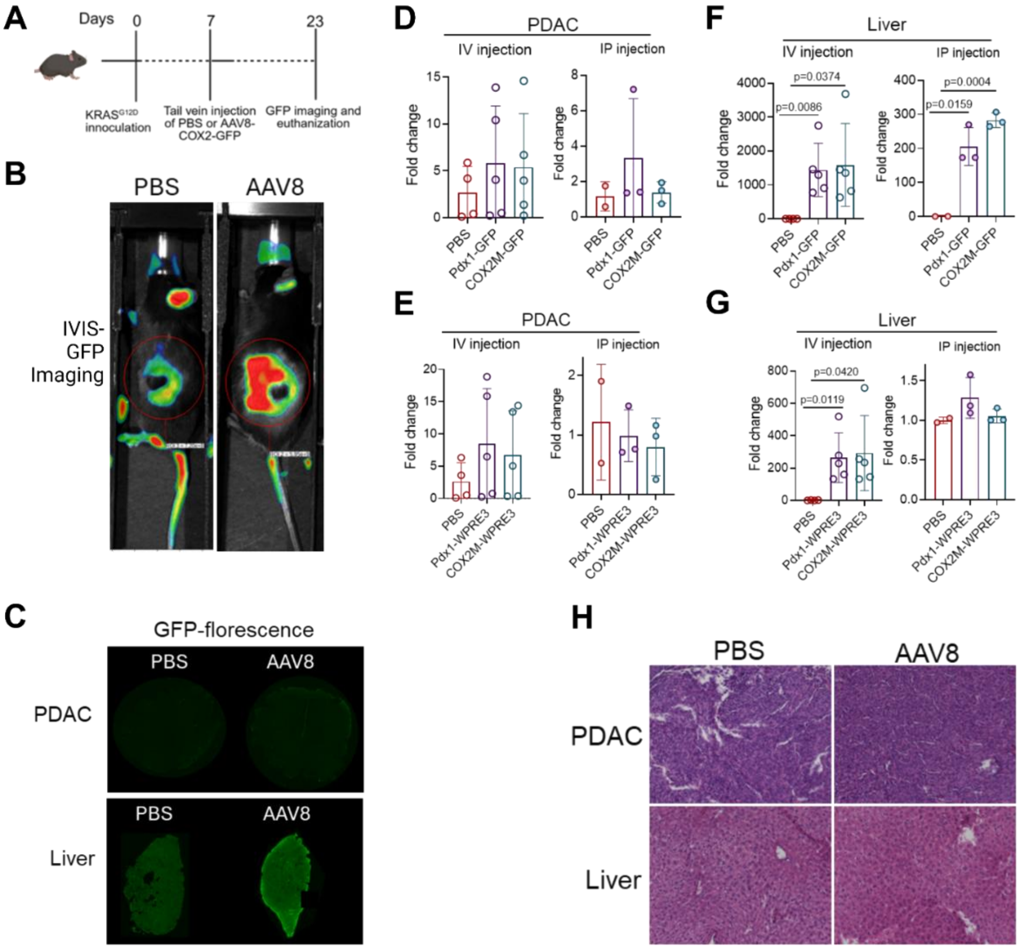



**Figure S3: AAV8 administration accumulates in the liver and showed no effect on tissue histology**. (A) Schematics outlining tumor establishment and administration protocols. To establish orthotopic PDAC-bearing mice, each wild-type C57BL/6 mouse receives intra-pancreas inoculation of mouse KRAS$^{G12D}$ cell line (5 x $10^4$/mouse) at day 0. On day 7, tumor-bearing mice were randomized in 3 groups. Group 1 received PBS; 2 received AAV8-Pdx1-GFP ($10^{11}$ vg/mouse); and 3 received AAV8-COX2M-GFP ($10^{11}$ vg/mouse). Administration was either intravenous or intraperitoneal route. On day 23, live mice were imaged to assess GFP fluorescence followed by euthanization. (B) Figure showing IVIS GFP florescence. Live mice were imaged by IVIS imaging technology. (C). Assessment of GFP florescence in tissue section. Tissue sections from PDAC and liver tissues were prepared and observed under the microscope for GFP expression. (D&E). Transcriptomic assessment of GFP and WPRE3 in PDAC tissue. Total RNA was extracted from tumors cross all groups and reversed to cDNA. GFP and WPRE3 (a viral enhancer element in the AAV plasmid) mRNA level expressions were evaluated using RT-qPCR. (F&G). Transcriptomic assessment of GFP and WPRE3 in liver tissue. GFP and WPRE3 mRNA expression were assessed in a similar approach to (D&E). (H). Histological assessment of PDAC and liver tissues. Tissue sections from PDAC and liver tissues were stained with hematoxylin and eosin for histological examination.

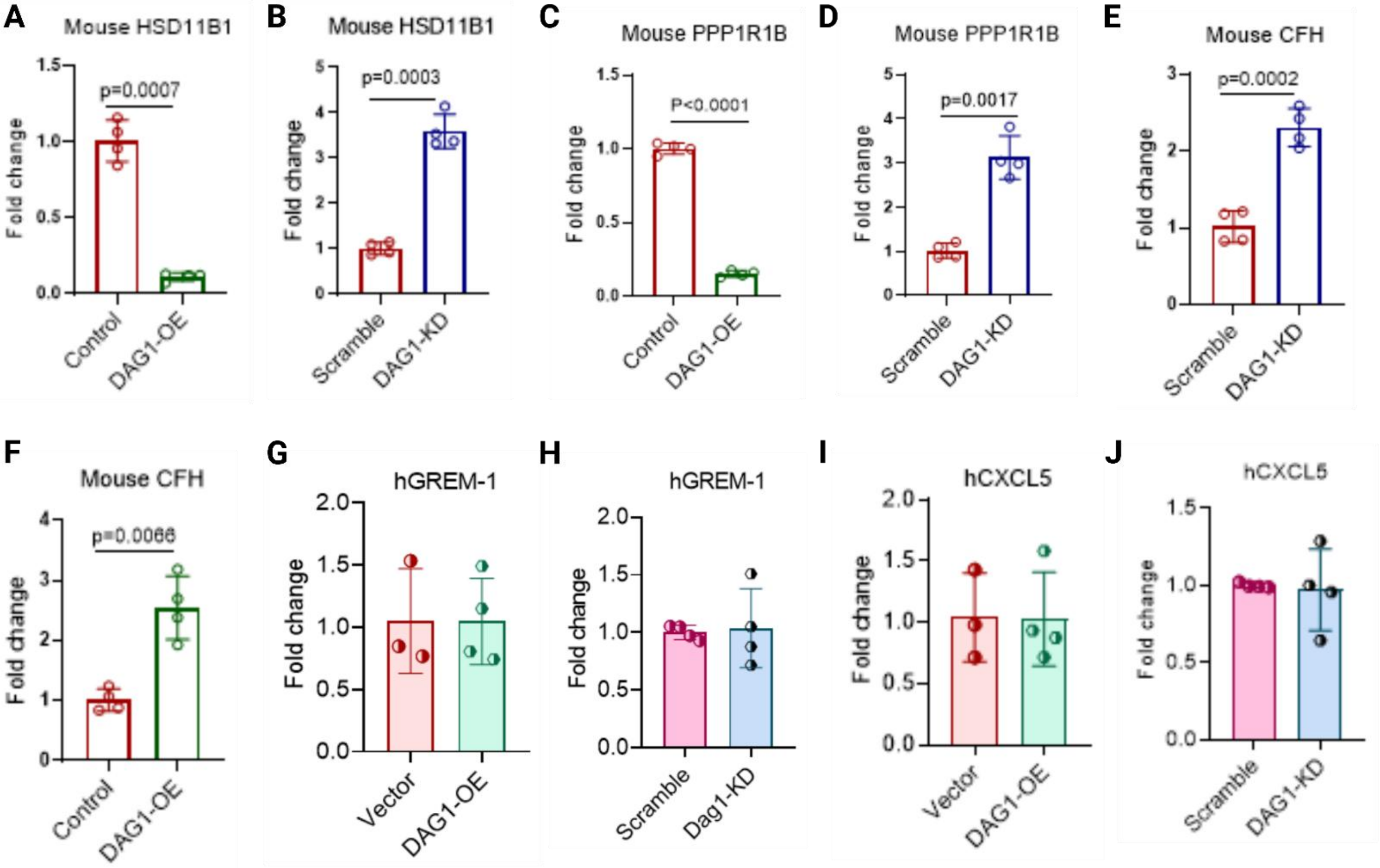


**Figure S4. DAG1 modulation alters gene expression in human and mouse PDAC cell.** DEGs from DAG-1-KD cell were validated in mouse $KRAS^{G12D}$ (A-F) and human ASPC-1 (G-J) PDAC cells.

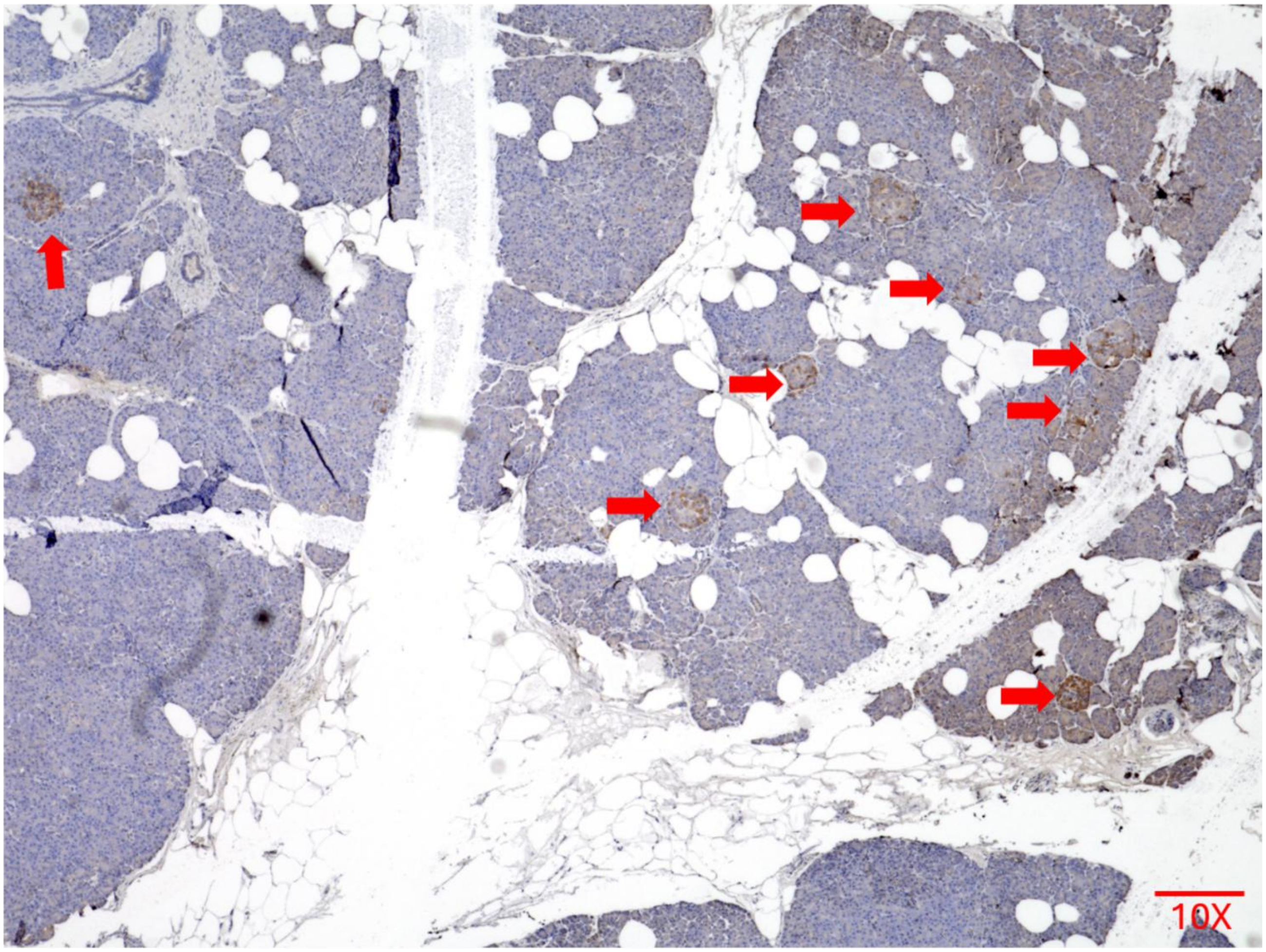


**Figure S5. Human pancreatic islet cells distinctively expresses Gremlin-1 protein**. Pancreatic tissue were harvested from C57BL/6 mice and processed into tissue sections. IHC staining and analysis was performed to detect Gremlin-1 expression.

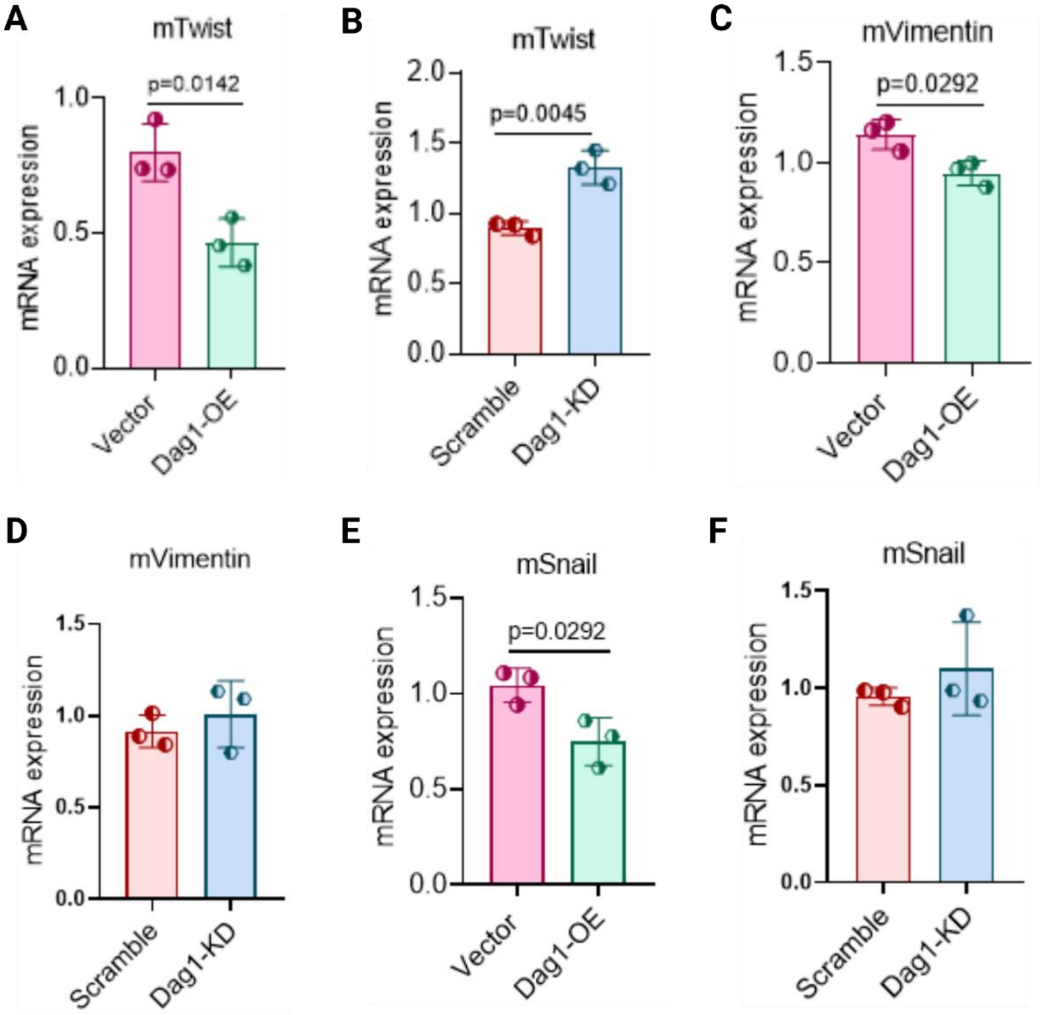


**Figure S6. DAG1 modulation alters the expression of EMT-related genes.** (A-F) Dag-1 overexpression and knockdown were induced in KRASG12D cell line. qPCR analysis was performed to assess Epithelial-to-Mesenchymal (EMT)-related genes.

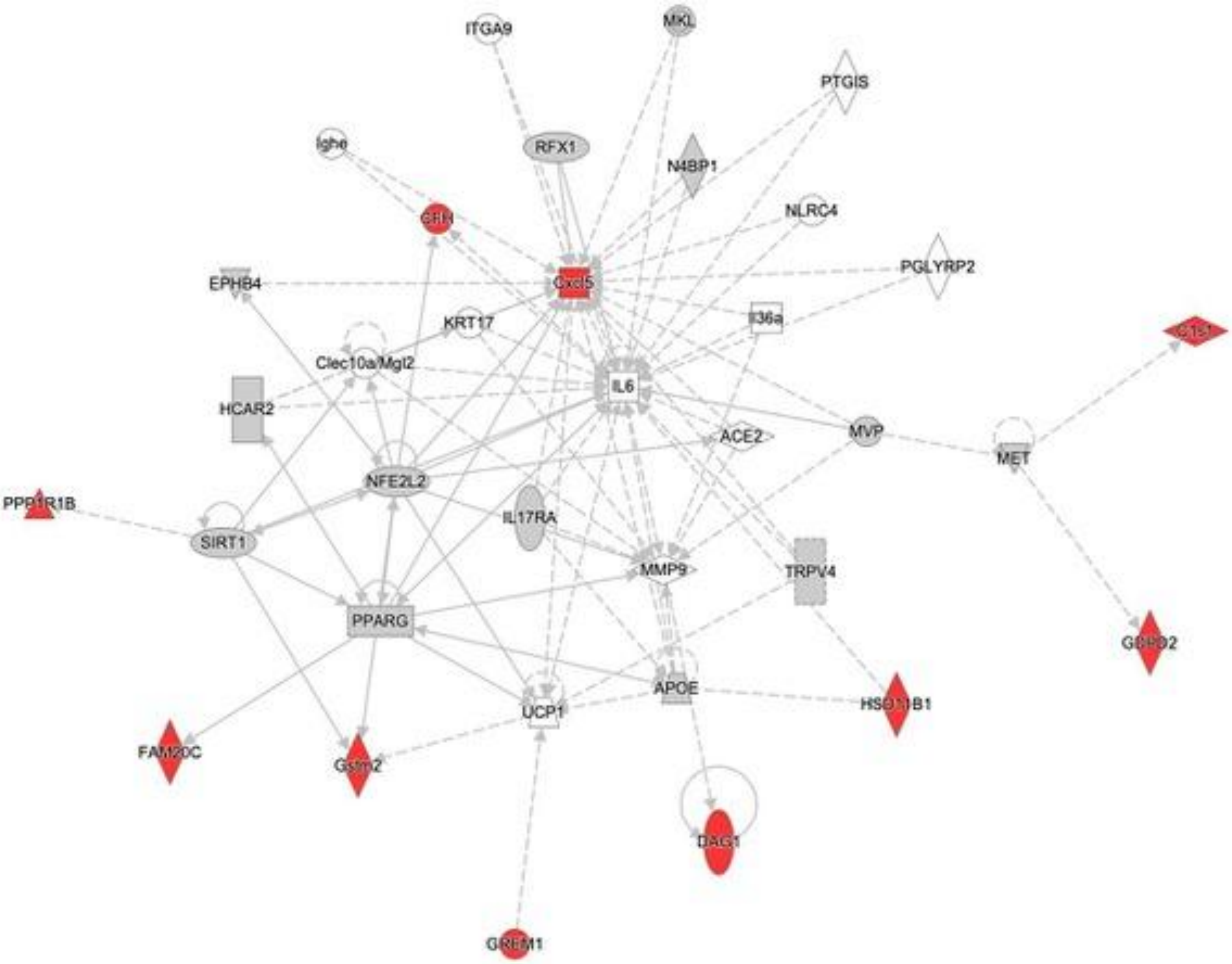


**Figure S7: Ingenuity pathway analysis reveals indirect regulation of GREM1 by DAG1**

### Tables

#### Table S1: Non-PDAC patients de-identified information

| Biobank ID | Pathological diagnosis |
|---|---|
| 2388 | Serous cyctoadenoma |
| 2729 | Benign cyst |
| 3144 | Dermoid cyst |
| 3460 | Benign cyst |
| 4007 | Epidermoid cyst |

#### Table S2: List of primers

| Genes | Sequences |
|---|---|
| Mus-Dag1-F | CTTGAGGCGTCCATGCACT |
| Mus-Dag1-R | CGTACCGTCTGGAATGCCAA |
| Hu-DAG1-F | CTCTCTGTGGTTATGGCTCAGT |
| Hu-DAG1-R | CTGTTGGAATGGTCACTCGAAAT |
| EGFP-F | GAGCGCACCATCTTCTTCAA |
| EGFP-R | TCCTTGAAGTCGATGCCCTT |
| Mus-18s-F | AAGTCCCTGCCCTTTGTACACA |
| Mus-18s-R | GCCTCACTAAACCATCCAATCG |
| Hu-18S-F | GTAACCCGTTGAACCCCATT |
| Hu-18S-R | CCATCCAATCGGTAGTAGCG |
| WPRE3-F | GCTATTGCTTCCCGTATGGC |
| WPRE3-R | GGAATTGTCAGTGCCCAACA |
| Mus-Grem1-F | GGGACCCTACTGCCAACAG |
| Mus-Grem1-R | TTTGCACCAATCTCGCTTCAG |
| Hu-GREM1-F | CGGAGCGCAAATACCTGAAG |
| Hu-GREM1-R | GGTTGATGATGGTGCGACTGT |
| Hu-CXCL5-F | AGCTGCGTTGCGTTTGTTTAC |
| Hu-CXCL5-R | TGGCGAACACTTGCAGATTAC |
| Mus-Cxcl5-F | GTTCCATCTCGCCATTCATGC |
| Mus-Cxcl5-R | GCGGCTATGACTGAGGAAGG |
| Mus-Snail-F | CACACGCTGCCTTGTGTCT |
| Mus-Snail-R | GGTCAGCAAAAGCACGGTT |
| Mus-Vimentin-F | TCCACACGCACCTACAGTCT |

| | |
|---|---|
| Mus-Vimentin-R | CCGAGGACCGGGTCACATA |
| Mus-Twist-F | CAGCCGCTATTCGTGCTTG |
| Mus-Twist-R | ACCTAAAAGGCTCTCGGAGTAG |
| Mus-C1rl-F | AAGGCGACTCTGTCACAATTTC |
| Mus-C1rl-R | AGGCTCCTACCAGAAGATACAAA |
| Mus-Cfh-F | CAGGCTACCTACAAATGCCG |
| Mus-Cfh-R | TCCGACATATCCTGGATGGGT |
| Mus-Hsd11b1-F | GGAGCCCATGTGGTATTGACT |
| Mus-Hsd11b1-R | CCGCAAATGTCATGTCTTCCAT |

**Table S3: List of antibodies**

| Antibody | Host | Vendor | Catalog # |
|---|---|---|---|
| Met | Rabbit | Cell signaling | 8198T |
| ABTB2 | Rabbit | Proteintech | 24323-1-AP |
| CDK4 | Rabbit | Cell signaling | 12790T |
| p-Akt | Rabbit | Cell signaling | 2965S |
| c-Jun | Rabbit | Cell signaling | 9165T |
| TCF4/TCF7 | Rabbit | Cell signaling | 2569T |
| GAPDH | Rabbit | Cell signaling | 8884S |
| β-actin | Rabbit | Cell signaling | 4967S |
| p-GSK-3β (S9) | Rabbit | Cell signaling | 5558T |
| Cytochrome C | Rabbit | Cell signaling | 4272S |
| c-Myc | Rabbit | Cell signaling | 5605T |
| p-Akt (S473) | Rabbit | Cell signaling | 4058S; 4060S |
| Bcl2 | Rabbit | Cell signaling | 3498S |
| Survivin | Rabbit | Cell signaling | 2808S |
| β-catenin (S45) | Rabbit | Cell signaling | 19807S |
| Cyclin D1 | Rabbit | Cell signaling | 2978S |
| Akt | Rabbit | Cell signaling | 9272S |
| LEF1 | Rabbit | Cell signaling | 2230T |
| TCF1/TCF7 | Rabbit | Cell signaling | 2203S |
| GSK-3β | Rabbit | Cell signaling | 12456S |
| p-Rb (S780) | Rabbit | Cell signaling | 8180S |
| p-Rb (807/811) | Rabbit | Cell signaling | 8516S |

| | | | |
|---|---|---|---|
| Met | Mouse | Cell signaling | 3127L |
| Axin1 | Rabbit | Cell signaling | 2087S |
| p-LRP6 | Rabbit | Cell signaling | 2568S |
| Cyclin D3 | Mouse | Cell signaling | 2936S |
| Cleaved PARP | Rabbit | Cell signaling | 94885S |
| LRP6 | Rabbit | Cell signaling | 3395S |
| Cleaved PARP | Mouse | Cell signaling | 9548S |
| p-β-catenin (S552) | Rabbit | Cell signaling | 5651T |
| p-β-catenin (S675) | Rabbit | Cell signaling | 4176T |
| LRP6 | Rabbit | Cell signaling | 3395T |
| p-LRP6 | Rabbit | Cell signaling | 2568T |
| pGSK-3β (S21/9) | Rabbit | Cell signaling | 8566T |
| p-Akt (7500) | Rabbit | Cell signaling | 2965S |
| Ki67 | Rabbit | Abcam | 16667 |
| Bad | Rabbit | Cell signaling | 9239S |
| CD31 | Rabbit | Abcam | 28364 |
| DAG1 | Rabbit | Proteintech | 11017-1-AP |
| GREM1 | Rabbit | Bioss | BS-1475R |
| mCD31 | Rabbit | Cell Signaling | 77699 |

### C: Vector maps

Vector: mCherry

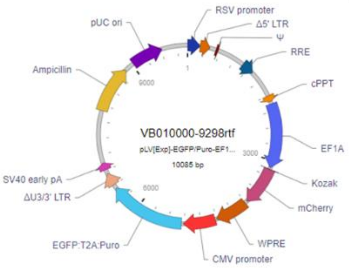


Dag1-OE

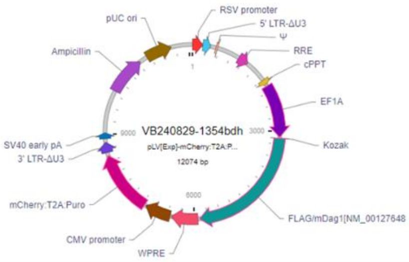


Scramble shRNA

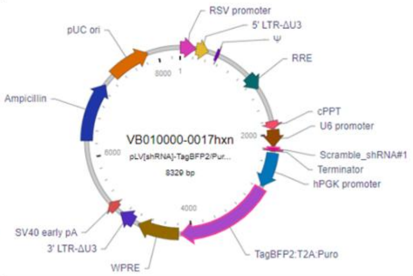


ShRNA1

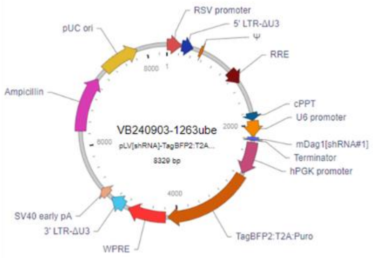


ShRNA2

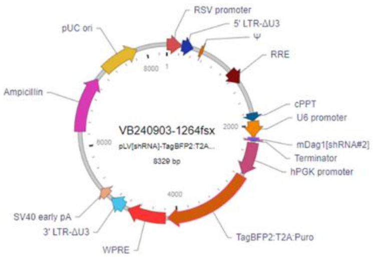


ShRNA3

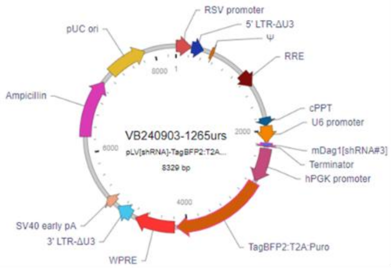


Abtb2 overexpression plasmid

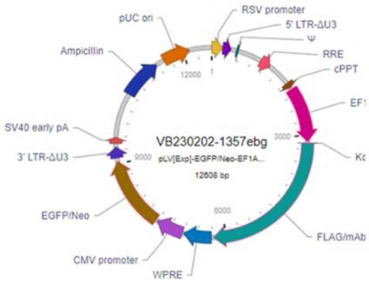


Abtb2 shRNA

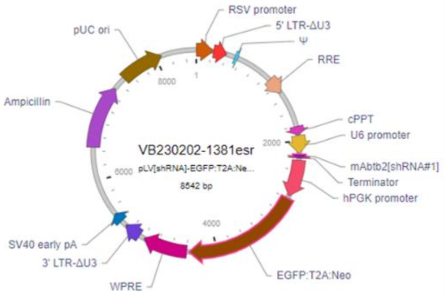


AAV-Abtb2

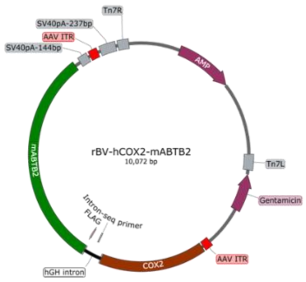


**pAAV-COX2M-EGFP-WPRE3-SV40PolyA**

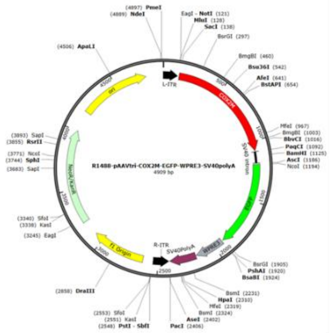


**pAAV-COX2M-mDag1-WPRE3-SV40PolyA**

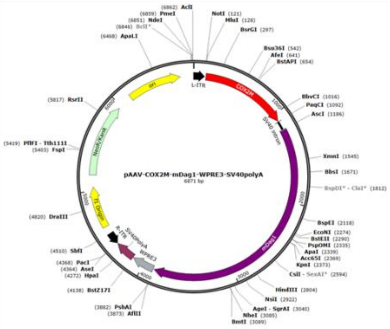


**pAAV-COX2M-hDAG1-WPRE3-SV40PolyA**

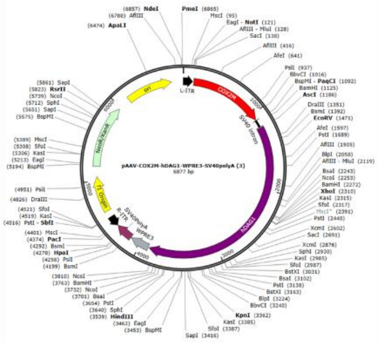
